# An engineered IgG Fc-bearing protein activator of myeloid cells is a potent nucleic acid vaccine adjuvant

**DOI:** 10.64898/2026.12.01.770205

**Authors:** Maria Salvador-Mira, Elena Jimenez-Garcia, Marta Rubio-Camacho, Pablo Garcia-Valtanen

## Abstract

Adjuvants are key components of vaccines that trigger innate immune mechanisms to boost subsequent antigen-specific responses. Yet, the potential of membrane adjuvants or adjuvants specifically designed to boost the immune response to membrane antigens remains largely unexplored. Here, we created nucleic acid vaccine adjuvants (NAVA) to interact with and modulate myeloid cells with the aim of increasing phagocytosis and antigen presentation. To that end, we fused IgG constant heavy chain domains to the transmembrane domain of CD70, resulting in high membrane expression of IgG Fc on transfected cells. In ex vivo cultures of human myeloid cells, an adjuvant bearing the Fc of human IgG1 (hNAVA) significantly increased phagocytosis and CXCL10 and IL-1RA secretion, whereas one bearing mouse Fc IgG2a (mNAVA) partially inhibited phagocytosis in equivalent mouse cells. In combination with DNA vaccines against viral membrane antigens, hNAVA had a boosting effect on antigen-specific humoral and T cell-mediated responses preceded by upregulation of MHC-II expression on skin dendritic cells at the site of injection. In contrast, mNAVA did not improve vaccine responses. Together, our data provide valuable proof-of-concept for the design and use of membrane-anchored adjuvants to interact with and modulate the function of immune cells at the cell-membrane interface.

## INTRODUCTION

Vaccines are arguably the most efficacious and safe medicines to prevent human disease caused by viruses and the only medical intervention that has achieved complete, global eradication of a viral pathogen (*1*, *2*). The selection of the vaccine antigen(s) is crucial during vaccine development. Viral surface antigens, such as capsid, envelope or fusion proteins, decorate their respective virion particles making them ideal targets for neutralizing antibodies (nAbs) (*3–5*). Likewise, antigen-specific cell-mediated immunity is also directed at surface antigens after vaccination (*4*, *6–8*) and infection (*9–11*). Concordantly, several viral vaccines that consist exclusively or partially of surface viral antigens have proven highly successful in humans (*12–18*).

In this regard, nucleic acid-encoded vaccines present advantages over other types of vaccines since they enable the design of spatially directed antigens via the inclusion of native or synthetic signal peptide and relevant protein domain-encoding sequences. This approach permits the expression of viral envelope and fusion proteins as membrane-anchored antigens in vaccinated cells, replicating what occurs during natural infection. COVID-19 mRNA vaccines mRNA-1273 (Moderna) and BNT162b2 (Pfizer-Biontech), COVID-19 DNA vaccines INO-4800 (Inovio Pharmaceuticals) and ZyCoV-D (Zydus Cadila) and Respiratory Syncytial Virus (RSV) mRNA vaccine mRNA-1345 all encode full length viral membrane-anchored fusion proteins and confer high levels of protection in humans (*18–22*).

The design and selection of adjuvants is also critical for the success of a vaccine. In human vaccinology, the last three decades have seen the most significant development of adjuvant science and technology, leveraging a multitude of innate immune mechanisms to create new adjuvants that boost vaccine efficacy (*23*, *24*). Yet, expressing membrane-anchored adjuvants has remained largely unexplored. Known immune mechanisms provide a basis for explaining the advantage of using membrane antigens and immunogens. For example, antigen presenting cells (APCs), such as dendritic cells or macrophages, can potentially acquire entire antigens and present them on their membranes to B cells (*25*, *26*). Naïve B cells, in turn, are efficiently activated when they encounter cognate membrane-anchored antigen, which facilitates the formation of the immune synapse between them and the antigen presenting cell (*27*). Moreover, membrane-expressed antigens and peptide-loaded MHC molecules can be exchanged between B cells and dendritic cells via a phagocytic-like mechanism termed trogocytosis (*28*, *29*). These mechanisms highlight the relevance of antigen and molecular interactions at the membrane interface. It is then reasonable to think that incrementing the magnitude or rate of such interactions could be utilized to boost the presentation of membrane antigens in the context of vaccination.

Engaging membrane Ig Fc domain receptors (FcRs) is a prototypical cue for inducing phagocytosis. In COS-1 fibroblasts, devoid of FcRs, transient expression of human FcγRs I-III leads to strong phagocytic activity in the presence of IgG-sensitized red blood cells (*30*). Likewise, haematopoietic myeloid cells express one or more FcRs that, among other functions, promote phagocytosis of Ig-opsonized microorganisms (*31*). Also, the number and surface density of the FcRs engaged is an important determinant of the magnitude of the subsequent phagocytic response (*32*, *33*). Accordingly, artificial upregulation of FcγR in mouse bone marrow-derived macrophages leads to increased phagocytosis, motility and immune activation (*34*).

In this proof-of-concept study, we set out to exploit the known activity of FcRs in antigen presenting cells of the myeloid compartment (e.g., macrophages or dendritic cells) for enhancing responses to membrane-anchored antigen vaccines. Our team designed two nucleic acid vaccine-encoded adjuvants (NAVA) that expose the Fc domains of human IgG1 (hNAVA) and mouse IgG2a (mNAVA), respectively, to the extracellular environment. Ex vivo, hNAVA was able to engage FcRs on myeloid cells and induce phagocytosis and immune activation. On the contrary, mNAVA inhibited phagocytosis in similar experiments. In in vivo immunizations, hNAVA boosted antigen-specific humoral and cell-mediated responses in C57BL/6JOlaHsd mice whereas mNAVA did not improve the measured responses with antigen alone. In summary, we have designed a vaccine-encoded adjuvant, hNAVA, that is able to interact with myeloid cells at the cell membrane interface to modulate immune function and improve vaccine efficacy.

## RESULTS

### Design and in vitro activity of hNAVA

To direct the constant heavy chain immunoglobulin domains (CH2 and CH3) of human IgG1 to the plasma membrane, we fused it to the N-terminus of human CD70, containing its transmembrane and cytoplasmic domains (**Fig. 1A**). Human CD70 is a single-pass, type II transmembrane protein (*35*), which allows us to orientate the C-terminus hIgG1 CH2-CH3 outwardly on the cell surface. This way, CH2-CH3 in hNAVA can potentially bind to FcγRs found on the plasma membrane of nearby cells. In myeloid cells, we hypothesized that hNAVA can activate processes such as phagocytosis and chemokine and cytokine release which can be harnessed to adjuvant vaccine responses to antigens co-expressed with hNAVA on the cell membrane (**Fig. 1B**). First, we cloned the hNAVA DNA-encoding sequence into a plasmid vector containing an additional expression cassette for DsRed2, a fluorescent reporter (**Fig. 1C**). HEK 293 cells transfected with the resulting pDNA concurrently exhibited DsRed2 in the cytoplasm and hNAVA on their membrane, detected with anti-hIgG antibodies (**Fig. 1C**), confirming the expected location of hNAVA.

**Fig. 1.**
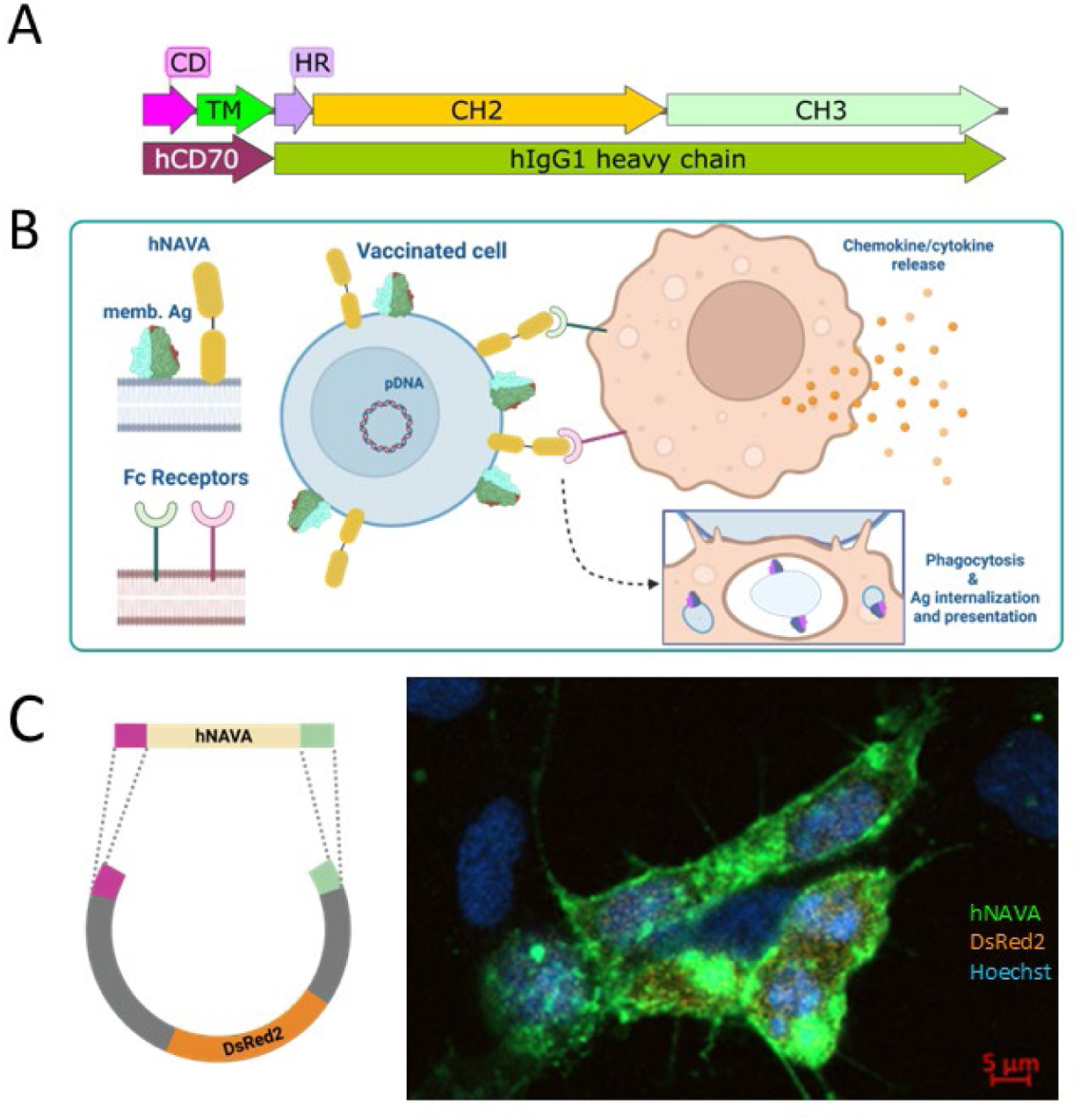
Molecular design of the DNA-encoding sequence for hNAVA. (A) NAVA DNA-encoding sequence components. Human CD70 Cytosolic domain containing the signal peptide (CD), transmembrane domain (TM), human IgG1 heavy chain hinge region (HR) and constant heavy chain domains 2 and 3 (CH2 and CH3) (B) Diagram showing the proposed mode of action of hNAVA for adjuvanting vaccine responses. Upon interaction with its putative receptors (FcRs) on antigen presenting cells such as macrophages, hNAVA will potentiate phagocytosis in these cells and the intake of antigens co-expressed along with hNAVA on the cell membrane of vaccinated cells. Engagement of FcRs will also lead to immune activation. (C) Representative confocal microscopy image showing hNAVA expression on HEK293 cell membranes after transfection with pDNA bearing the NAVA-encoding sequence and the fluorescent reporter protein DsRed2. Cell nuclei were stained with Hoechst. Figure 1A was created with SnapGene 8.2.2. Figures 1B and 1C were created with BioRender.com.

To source suitable cells to test the ability of hNAVA to act upon and modulate the function of human myeloid cells we differentiated macrophages from peripheral blood monocytes obtained from healthy donors. After the seven-day differentiation period in vitro, monocytes converted to larger cells (**Fig. S1A**) that exhibited morphologies and cell structures (e.g., filopodia), consistent with a macrophage phenotype (**Fig. S1B)**. Importantly, these monocyte-derived macrophages (MDMs) expressed several FcRs known to bind hIgG (**Fig. S1C**).

To test the capacity of hNAVA to induce phagocytosis, MDM cultures were stained with CFSE. In parallel, HEK cell cultures were transfected with the hNAVA-encoding or control pDNA encoding DsRed2. DsRed2 allowed us to ascertain that transfection efficiency was high (>60%) and similar in both cases. Subsequently, cell membranes and nuclei of live HEK^hNAVA^ and HEK^CONTROL^ cells were fluorescently labelled with DID and Hoechst 33258, respectively. HEK cultures were non-enzymatically detached and added to MDM cultures (**Fig. 2A**). The amount of membrane and nuclei material from HEK cells inside MDMs could then be relatively quantified by flow cytometry (**Fig. S2**). After a 3-hour incubation period, HEK^hNAVA^ membrane (**Fig. 2B**) and nuclei (**Fig. 2C**) material was transferred to MDMs in a dose-dependent manner and to a much greater extent than in equivalent co-cultures with HEK^CONTROL^ cells. This trend was further confirmed with MDMs derived from monocytes from four different healthy donors (**Fig. 2D**). Consistent with these data, confocal images of MDM-HEK^hNAVA^ cultures showed uptake of HEK^hNAVA^ membrane material by MDMs at sites of contact between these cells where hNAVA can engage FcRs on the MDM surface (**Fig. 2E**). Consistent with the phagocytosis data and our hypothesis, in cultures where MDMs were incubated with HEK^hNAVA^ effector molecules CXCL10 and IL-1RA were upregulated in supernatants, indicative of MDM immune activation after hNAVA engaged FcRs (**Fig. 2F**).

**Fig. 2.**
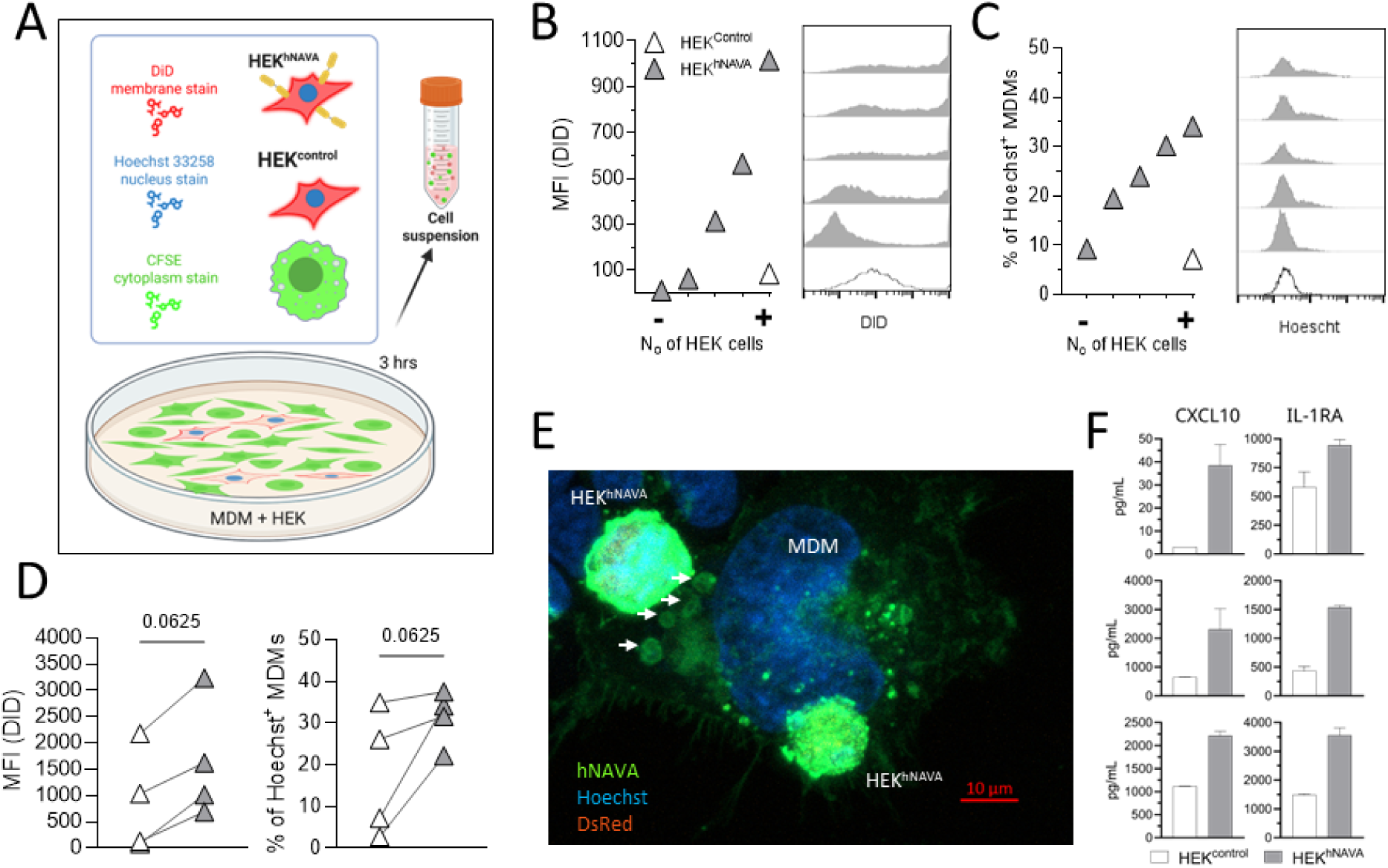
In vitro hNAVA immune modulation of monocyte-derived macrophages. (A) Co-culture experimental setup where the membrane and nuclei of live HEK293 cells expressing NAVA (HEK^NAVA^) or control (HEK^CONTROL^) were stained with DID and Hoechst fluorescent probes, respectively, and added to CFSE-labelled healthy donor MDM cultures. After 3 h, cells were detached for subsequent evaluation of phagocytosis by MDMs quantified by flow cytometry measuring DID and Hoechst uptake by MDMs, respectively. (B) DID and (C) Hoechst uptake by MDMs when co-cultured with increasing numbers HEK^NAVA^ cells (grey triangles) or compared to HEK^CONTROL^ (empty triangles) and representative fluorescence histograms of each condition (D) DID-associated median fluorescence intensity in MDMs from healthy donors (n = 4) co-cultured with 50,000 HEK^NAVA^ or HEK^CONTROL^ cells and percentage of Hoechst-positive MDMs in the same cultures. (E) Confocal microscopy image of HEK^NAVA^ and MDM co-cultures stained as in Fig 1C showing MDM-internalized membrane fragments consistent with trogocytosis (white arrows). (F) CXCL10 and IL-1RA concentration in MDM culture supernatants from three healthy donors after incubation with HEK^NAVA^ (grey bars) and HEK^CONTROL^ cells (empty bars) for 24 hrs. p values calculated using one-tailed, non-parametric Wilcoxon test to compare groups are shown in D. Figure 2A were created with BioRender.com.

### Design and in vitro activity of mNAVA

Human and mouse IgG molecules are structurally similar. In both, heavy chain domains of the different IgG subclasses can bind one or more FcγRs. However, homologous human and mouse IgG subclasses do not necessarily bind equivalent FcRs (*36*). Moreover, there is significantly cross-reactivity between human IgG1 and mouse IgG2a, which efficiently bind to FcγRs belonging to the other species (*36–38*) (**Fig. 3A**). In preparation for testing hNAVA as a vaccine adjuvant in vivo, we decided to include a mouse counterpart based on murine IgG2a and following the same principles as for hNAVA (**Fig. 3B**). We then performed mouse MDM and HEK^mNAVA^ co-culture experiments to evaluate phagocytosis induction. Contrary to hNAVA, mNAVA on the surface of HEK cells inhibited phagocytosis as evidenced by the reduced amount of DID in murine MDMs, compared to HEK^CONTROL^ cells (**Fig. 3C**). Additionally, we could not observe differences in the amount of HEK nuclei material in MDMs between both groups (**Fig. 3C**).

**Fig. 3.**
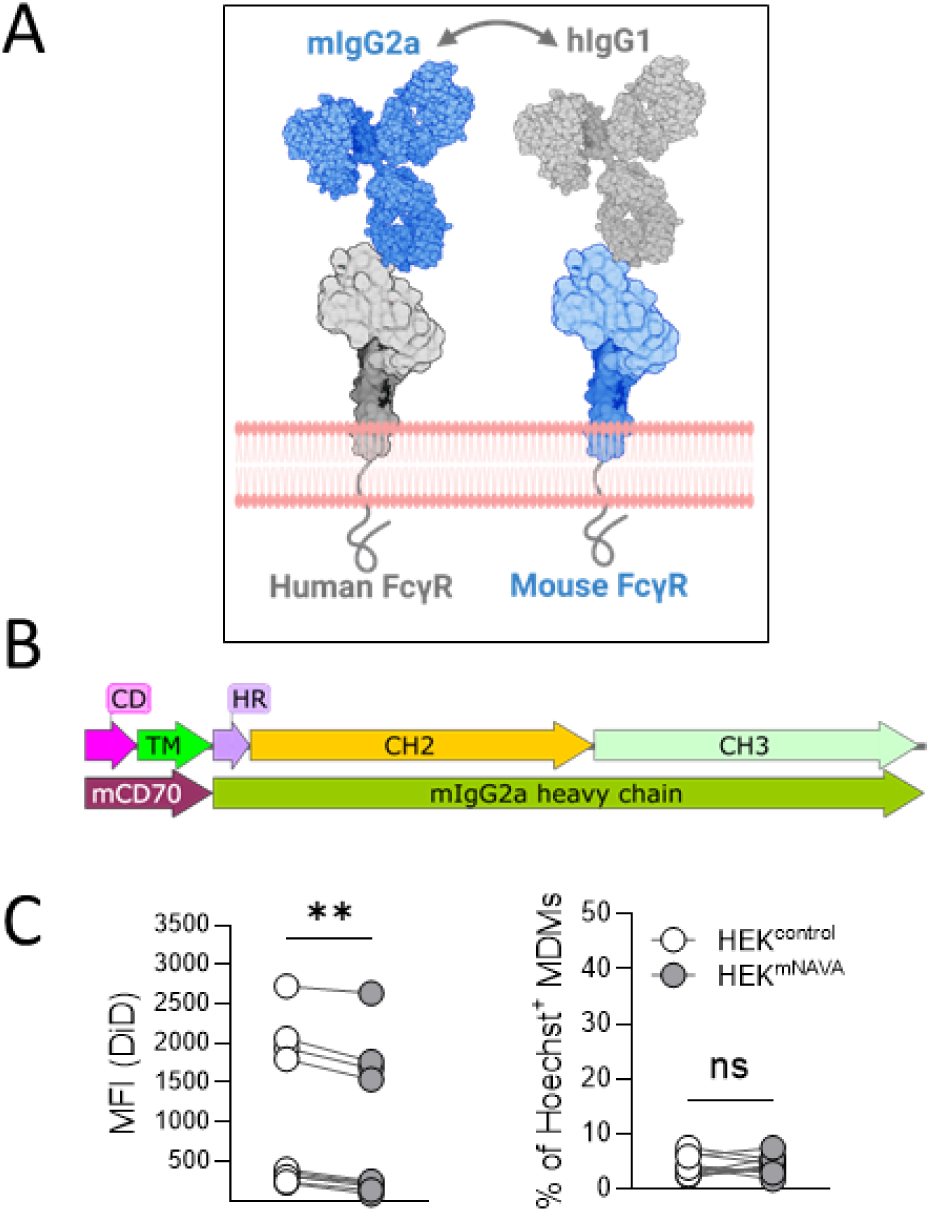
Murine NAVA design and effect upon MDMs ex vivo. (A) Diagram representing the existing cross-reactivity between hIgG1 and mIgG2a and their receptors based previous work by others (refs. (37, 38)). (B) mNAVA DNA-encoding sequence components mirroring the design of hNAVA. (C) DID-associated median fluorescence intensity in MDMs from C57BL/6JOlaHsd mice (n = 9) co-cultured with 50,000 HEK^mNAVA^ or HEK^CONTROL^ cells and percentage of Hoechst-positive MDMs in the same cultures. p values calculated using one-tailed, non-parametric Wilcoxon test to compare groups. ** p <0.01. Figure 3A created with BioRender.com. Figure 3B created with SnapGene 8.2.2.

### In vivo effect of hNAVA and mNAVA on humoral responses to a DNA HSV-2 gD vaccine

The type II Herpes Simplex Virus (HSV-2) glycoprotein D (gD) is a potent membrane vaccine antigen (*39–41*) for a human pathogen for which we do not have a vaccine yet. We separately cloned the HSV-2 gD, hNAVA and mNAVA DNA-encoding sequences into the GenCircle ^TM^ dsDNA vector (GenScript, Netherlands). For each construct the expression and localization of the antigen or adjuvant was confirmed after transfection in HEK 293 cells. Immunostaining and confocal imaging confirmed that all three proteins were predominantly expressed on the cell membrane of the HEK 293 cells (**Fig. 4A**). Importantly, HSV-2 gD was detected using serum from an HSV seropositive patient, indicating that there was epitope similarity between wild-type HSV gD and our vaccine antigen.

**Fig. 4.**
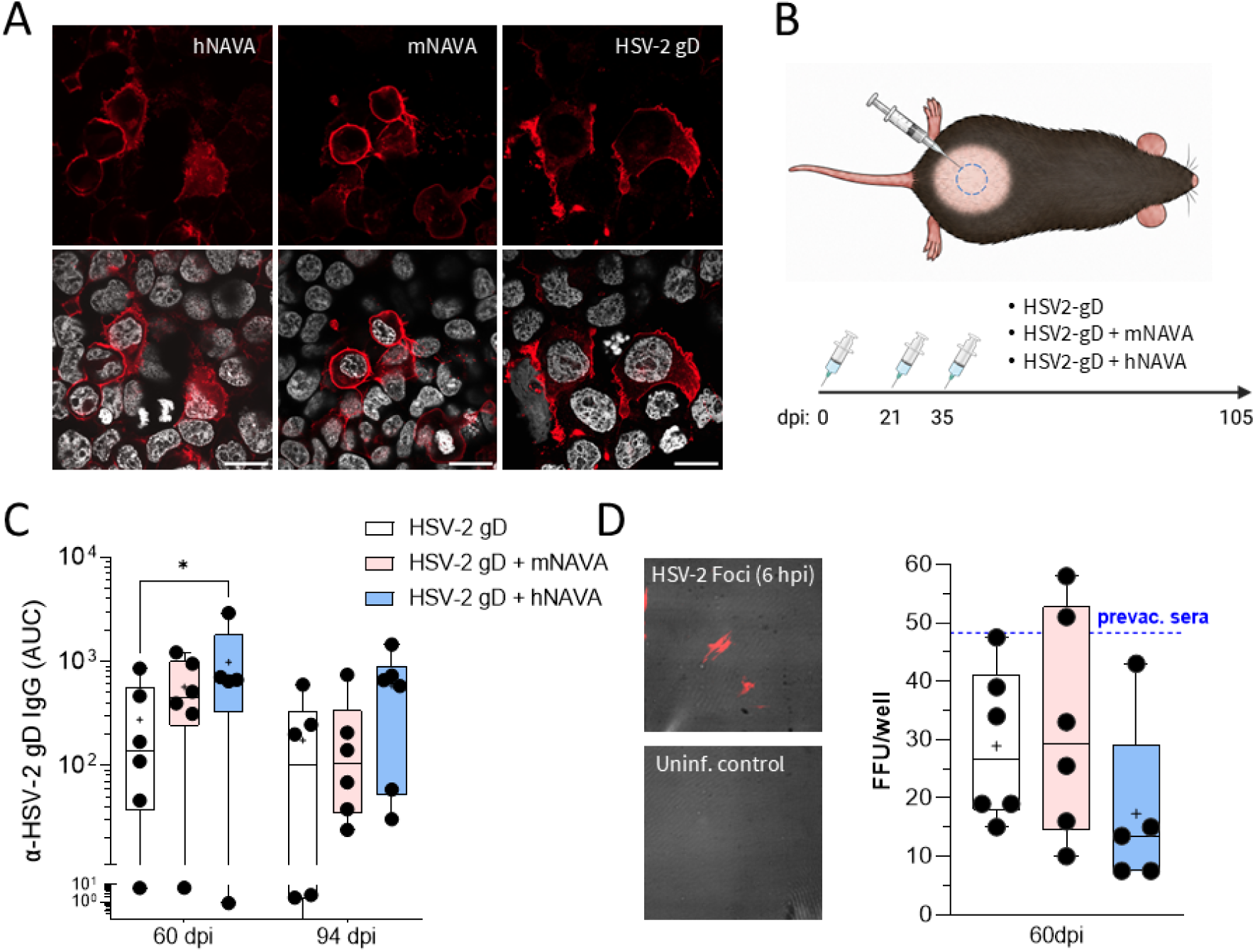
DNA vaccine humoral response in combination with hNAVA and mNAVA. (A) Confocal microscopy images showing adjuvant and antigen cell distribution. hNAVA, mNAVA and HSV-2 gD shown in red and nuclei stained with Hoechst in grey. (B) Body location used for intradermal injections and time of administration for the three vaccine doses. Doses were 20 µg for hNAVA and mNAVA and 25 µg for HSV-2 gD in all cases. (C) HSV-2 gD-specific IgG serum titres in mice from the different groups (N=6) at 60 and 94 dpi. (D) Live HSV-2 serum neutralization was evaluated counting HSV-2 foci after fluorescent immunostaining. The whole surface of the wells was imaged in an automatic manner and foci counted using Fiji (ImageJ). Graph shows focus forming units per well (FFU/well) in individual mice for all groups. Horizontal lines and crosses denote median and average values in each group. Error bars denote SDs. Statistically significant differences were determined by 2-way ANOVA (uncorrected Fisher´s LSD test) in C and ANOVA in D. * denotes p < 0.05. Figure B created with ChatGPT (Open AI).

The mouse back skin harbours a significant population of myeloid phagocytic and antigen presenting cells (*42*, *43*) and, therefore, we chose to administer our vaccine intradermally at this site. The HSV-2 gD construct was injected into C57BL/6JOlaHsd mice in the absence or in combination with either hNAVA or mNAVA DNA constructs, followed by two booster injections (**Fig. 4B**). After three doses, both adjuvants increased the serum-specific HSV-2 gD IgG at 60 dpi but only the difference between the group adjuvanted with hNAVA and the HSV-2 gD alone was statistically significant (**Fig. 4C**). At 94 dpi, although the trend was maintained all groups showed a reduction in HSV-2 gD IgG serum titres and no statistically significant differences were observed. Consistent with the vaccine specific IgG titres, 60 dpi sera in mice vaccinated in combination with hNAVA neutralized live HSV-2 virus in MRC-5 cells to a greater extent than those vaccinated with antigen and mNAVA or antigen alone (**Fig. 4D**). Group neutralization data were not statistically significantly different among groups.

### In vivo effect of hNAVA and mNAVA on T cell-mediated responses to a DNA HSV-2 gD vaccine

The magnitude of the HSV-2 gD-specific cell-mediated immune responses in the different experimental groups was assessed by performing an activation-induced marker (AIM) assay combined with intracellular cytokine staining (ICS). To that end, at 95 dpi, mice were euthanized and spleens excised. Spleens were processed to obtain cell suspensions which were plated and stimulated for 24 hours with a pool of overlapping 15-mer peptides spanning the whole HSV-2 gD sequence. It is important to note that our DNA-encoded HSV-2 gD, our recombinant HSV-2 gD used in ELISA assays and the peptide pool all share the same amino acid sequence. Subsequently, cells were stained with a panel of antibodies specific to mouse T cell immune phenotype, activation and cytokine markers **(Fig. 5A)**. Based on activation marker and cytokine expression, samples were analysed (gating strategy in **Fig. S3**) to quantify the frequency of activated T cells after peptide stimulation (**Fig. 5B**). Interferon gamma, a key effector molecule and marker for antigen-specificity in T cells, was statistically significantly upregulated in both CD8^+^ and CD4^+^ T cells in mice that received both the HSV-2 gD and hNAVA constructs (**Fig. 5C**), compared to other vaccinated groups. Interestingly, we observed that the difference was more pronounced in male mice than in females, although the trend was similar in both sexes. hNAVA also statistically significantly increased the formation of HSV-2 gD-specific cytotoxic CD8^+^ T cells as evidenced by the frequency of CD8^+^PRF1^+^GZMB^+^ cells detected after peptide stimulation. In this instance, both sexes exhibited similar frequencies of CD8^+^PRF1^+^GZMB^+^ cells. In all groups, CD4^+^CD25^+^ frequencies were similar and CD4^+^IFNg^+^CD25^+^ cells were upregulated in the group adjuvanted with hNAVA, though this difference was not statistically significant (**Fig. 5C**). The membrane activation marker CD69 was moderately upregulated in CD8^+^ T cells in the same group but statistical differences were significant only when comparing the groups receiving the adjuvants (**Fig. 5C**).

**Fig. 5.**
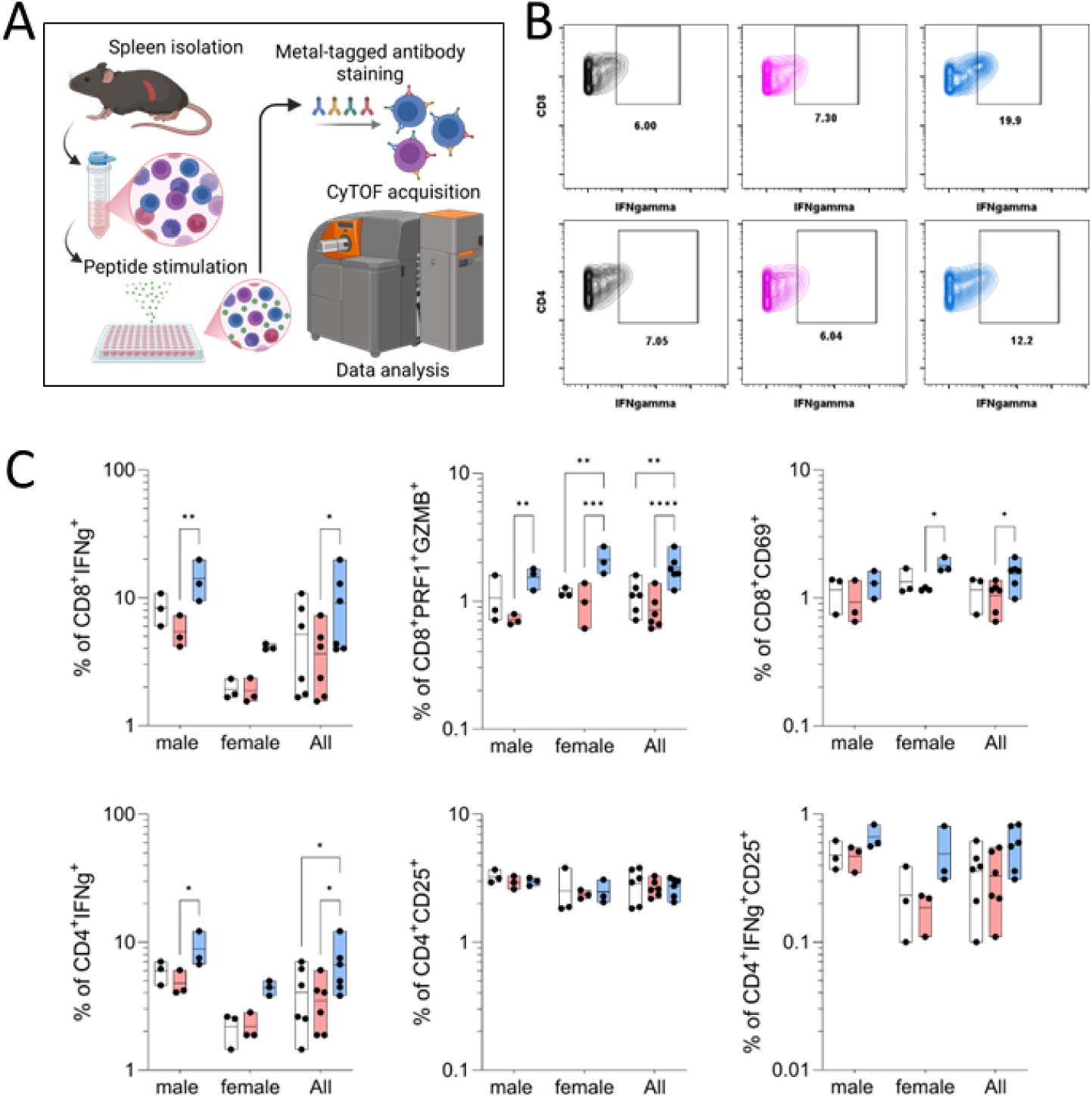
Vaccine antigen-specific T cells responses in combination with hNAVA and mNAVA. (A) Schematic of the AIM and ICS assay to identify and quantify HSV-2 gD-specific T cells in splenocytes of mice in the different experimental groups. (B) A gating strategy was used to establish cut-off expression of activation and cytokine markers (full gating strategy in Fig. S3). (C) IFNγ, PRF1, GZMB and CD69 were utilized to identify different antigen specific cytotoxic T cells (CD8+CD4-). In helper T cells (CD4+CD8-), markers CD25 and IFNγ were used similarly. In C, statistically significant differences were established with 2-way ANOVA (uncorrected Fisher’s LSD test). *, ** and *** denote p values < 0.05, 0.01 and 0.001, respectively. In B and C experimental groups are colour-coded as follows, black or empty (HSV-2 gD), pink (HSV-2 gD + mNAVA) and blue (HSV-2 gD + hNAVA). Figure 5A was created with BioRender.com.

### Effect of hNAVA and mNAVA on the immune response to a DNA RSV-F vaccine

The first two RSV vaccines approved in humans consist of recombinant RSV-F proteins (*44*, *45*). More recently, an mRNA vaccine, mRNA-1345 or mRESVIA® (Moderna Inc.), was approved for use in older adults to prevent RSV respiratory disease becoming the first effective membrane-anchored antigen-based RSV vaccine (*5*). We cloned the full, membrane-anchored RSV-F sequence in the GenCircle ^TM^ dsDNA vector and administered it with our adjuvants at the same doses and time points as in the HSV-2 gD vaccination experiment (**Fig. 6A**). We also checked the localization of RSV-F in HEK 293 cells transfected with the vaccine construct. RSV-F was localized in the cytosol to a greater extent than HSV-2 gD, as evidenced in confocal microscopy images of cells immunostained with RSV seropositive patient sera (**Fig. 6B**) and a commercial anti-RSV antibody (**Fig. 6C**). Flow cytometry data also showed that a significant proportion of signal after immunostaining was originated in the cytosol of RSV-F expressing cells after transfection with the vaccine construct (**Fig. 6D**).

**Fig. 6.**
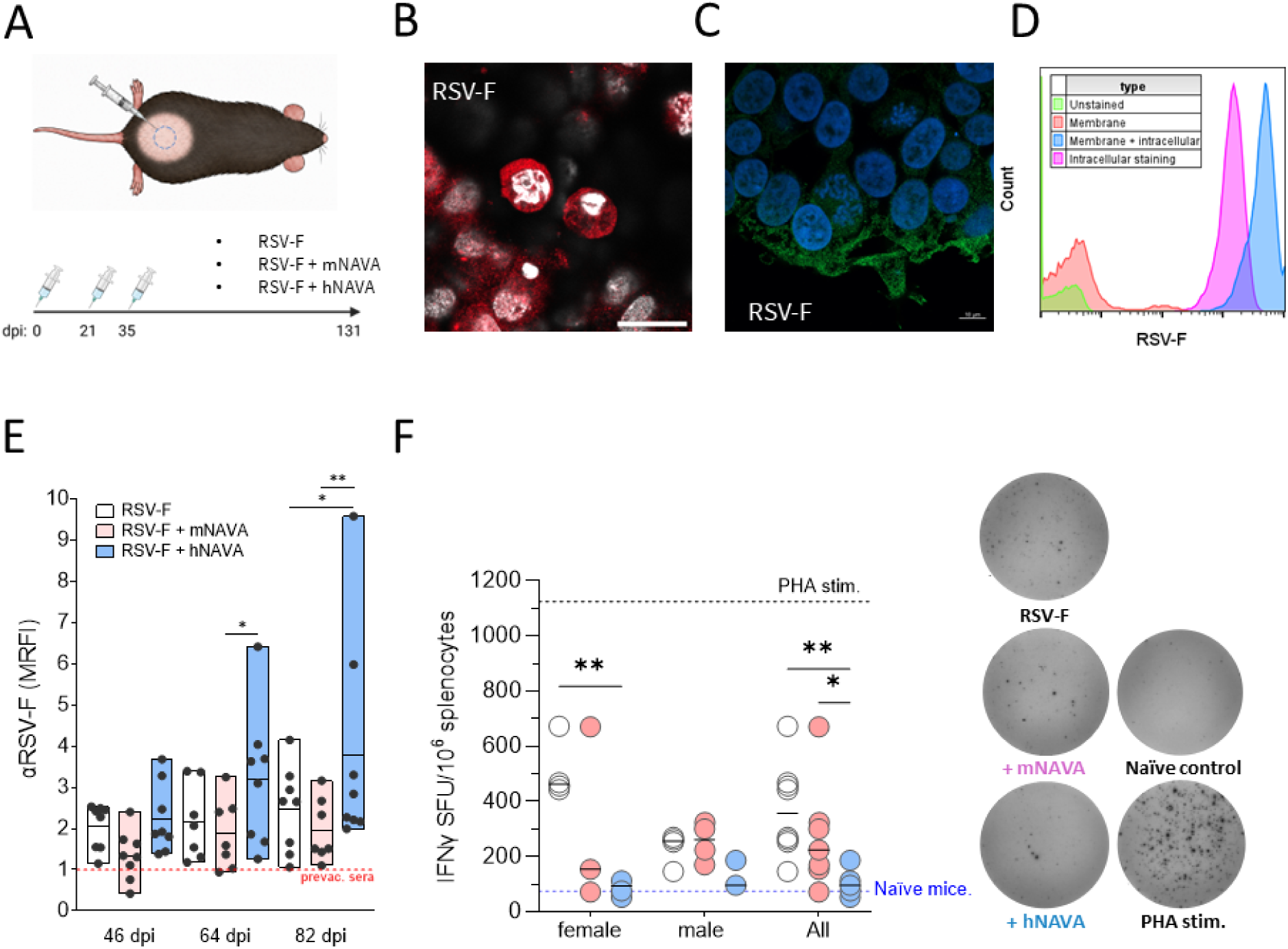
RSV-F DNA vaccine response in combination with hNAVA or mNAVA. (A) Body location used for intradermal injections and time of administration for the three vaccine doses. Doses were 20 µg for hNAVA and mNAVA and 25 µg for RSV-F in all cases. (B) Confocal images showing RSV-F localization in HEK 293 cells transfected with the vaccine construct and detected with a pool of RSV seropositive patient sera as primary antibody or (C) a commercial anti-RSV antibody. (D) Flow cytometry RSV-F expression histograms showing expression intensity, y-axis, for different cell compartments. (E) RSV-F-specific IgG serum titres in mice from the different groups (N=8) at 46, 64 and 82 dpi. (F) Sex-specific and aggregate frequency of IFNγ Spot Forming Units in splenocytes from mice in the different vaccination groups at 131 dpi. Experimental group representative ELISpot images. Statistically significant differences were established with ANOVA for mixed effects model E and F. *, ** and *** denote p values < 0.05, 0.01 and 0.001, respectively.

RSV-F-specific IgG levels were more elevated in mice that received hNAVA adjuvant at all times tested (46, 64 and 82 dpi) and statistically significantly higher than in mice in the vaccine only group at 82 dpi (**Fig. 6E**). At 131 dpi, RSV-F-specific cell mediated immunity was tested by means of IFNγ ELISPOT assay. Contrary to what we observed with HSV-2 gD, the results showed higher number of IFNγ spot forming units in splenocytes from mice in the RSV-F and RSV-F + mNAVA vaccinated groups than in those adjuvanted with hNAVA (**Fig. 6F**). We also observed that data from female mice was the main contributor to this difference. In summary, while the results were similar for both antigens (HSV-2 gD and RSV-F) in terms of the humoral responses induced in the presence of hNAVA, the antigen-specific cell-mediated responses differed. However, the methods and time points after the last vaccine dose at which these cell-mediated responses were measured differed in both instances.

### In vivo immune modulation of skin myeloid cells by hNAVA

On the one hand, our ex vivo experiments explored the effect of hNAVA and mNAVA on culture-derived macrophage-like cells, however, the skin of a mouse is much richer in myeloid cell phenotypes with phagocytic and antigen presentation functions that potentially express FcRs (*42*, *43*). On the other hand, the in vivo vaccination experiments also indicate that hNAVA enhances the immune response to membrane-anchored vaccine antigens. Yet, in these in vivo experiments, the direct effect of hNAVA on myeloid cells was not measured. To approach this question, we designed an experiment in which the local modulatory effect of hNAVA upon skin myeloid cells was tested. For that, each individual mouse was intradermally injected on one side of the lower back with the hNAVA construct (same dose as in vaccination experiments) and with PBS on the other. After 24 hours, the skin was excised at injection sites and homogenized to assess myeloid phenotypes and immune effector molecules CD86 and MHC II by mass cytometry (**Fig. 7A**). This design provided a robust internal control for each mouse, removing the effect of interindividual variability in immune cell composition. The percentage of myeloid cells (CD45^+^CD3^-^B220^-^CD11b^+^) in skin cell suspensions from mice that received the hNAVA construct was increased by 1.51-fold compared to PBS injected mice (**Fig. 7B**). Similarly, the frequency of dendritic cells (CD45^+^CD3e^-^B220^-^CD11b^+^CD11c^+^) was up by 1.82-fold and for macrophages (CD45^+^CD3e^-^B220^-^CD11b^+^F4/80^+^) 1.42-fold (**Fig. 7B**). None of these differences were statistically significant.

**Fig. 7.**
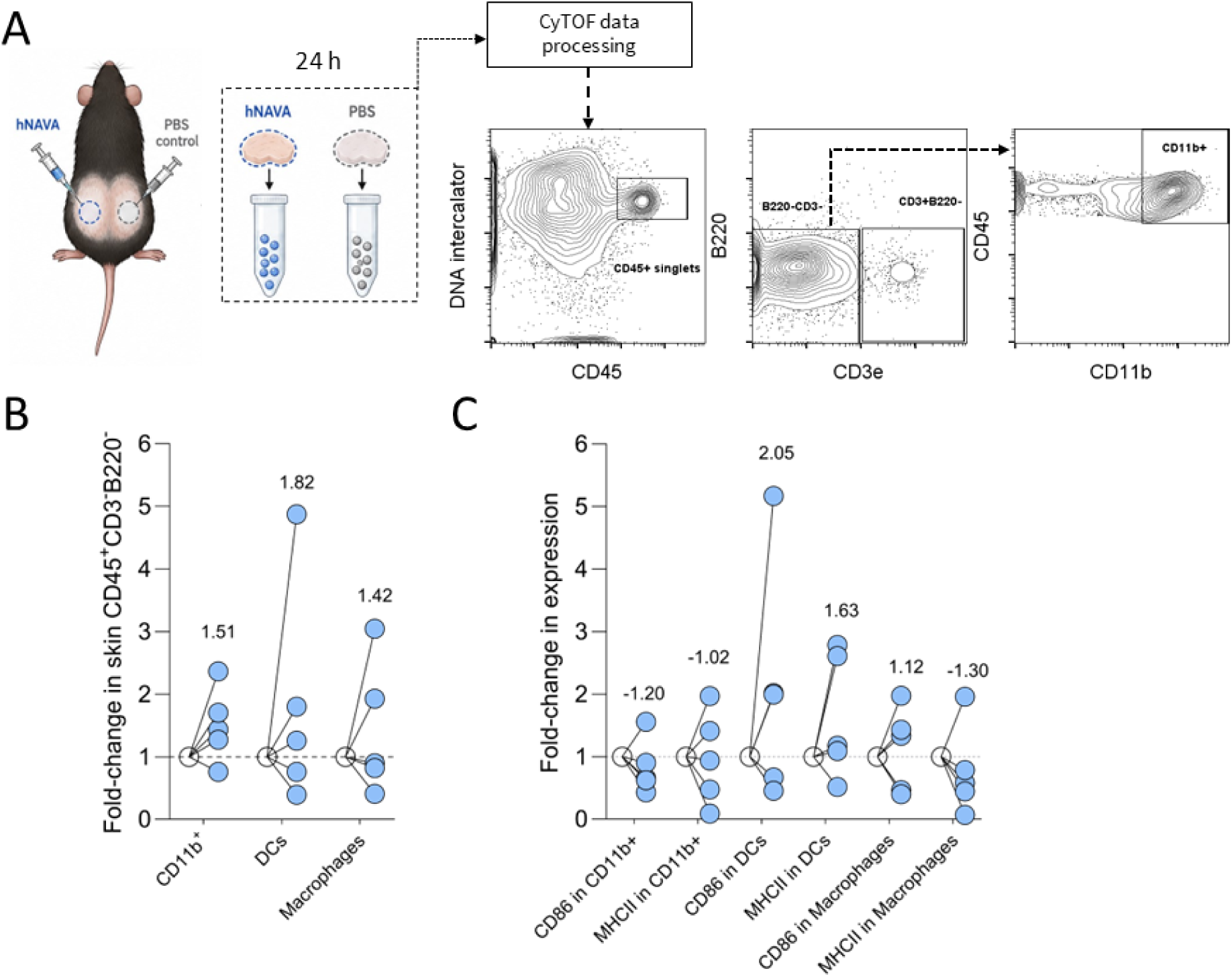
Immune modulation of skin myeloid cells by hNAVA. (A) Each mouse (N=5) was injected intradermally at two different sites in the lower back with 20 µg of the hNAVA construct or PBS. After 24 hours the skin at injection sites were excised to generate skin cell suspensions that were stained with a myeloid metal-tagged antibody panel, including CD86 and MHC II, for its subsequent analysis by mass cytometry. The general gating strategy is shown. (B) Individual mice myeloid cell (CD11b+), DC (CD11b+CD11c+) and macrophage (CD11b+F4/80+) frequencies in skin injected with the hNAVA construct (blue circles). Data is normalized by same population frequencies in skin injected with PBS for each mouse. (C) Individual mice, normalized CD86 and MHCII expression in myeloid, DC and macrophage compartments. Average fold values are indicated above the graphs for each group. Statistical significance in differences between groups was tested with Wilcoxon test and indicated only if p value < 0.05.

On the membrane of antigen-presenting cells (APCs), CD86 is an important effector molecule that interacts with and activates T cells through its ligands CTLA-4 and CD28 (*46*). hNAVA increased CD86 expression on DCs (2.05-fold) and moderately on macrophages (1.12-fold), compared with the same cells in skin injected with PBS (**Fig. 7C**). However, in all myeloid cells, CD86 was slightly reduced (−1.20-fold).

Because hNAVA improved antigen-specific humoral and cell-mediated responses we evaluated the expression of MHC-II as a marker of antigen presentation activity. Interestingly, on skin macrophages MHC-II was downregulated by hNAVA (−1.30-fold) (**Fig. 7C**). Yet, in DCs, MHCII was upregulated in 4 out of 5 mice (1.63-fold).

## DISCUSSION

In this study we sought to harness the phagocytic and antigen presenting function of myeloid cells to boost DNA vaccine responses. For that purpose, two different DNA-encoded, hybrid protein adjuvants were designed to target membrane IgG Fc domain-receptors FcRs. Both hybrid proteins comprised a Fc IgG domain tethered to the cell membrane by the N-terminus of human or mouse CD70. For our design, we selected the Fc domains of human IgG1 and mouse IgG2a generating hNAVA and mNAVA, respectively. In immune responses to protein Ags, hIgG1 is produced at concentrations higher than other serum IgG isotypes (*47*) and its Fc domain binds, with a varying degree of affinity, to all activating FcγRs on macrophages and DCs (*48*). The binding stoichiometry of FcγRs and IgG is 1:1 (*47*), which is a less restrictive model that likely facilitates the probability of the NAVA proteins binding FcγRs. Empirical evidence suggests that mouse IgG2a is the predominant serum isotype in response to viral infections (*49*) and its Fc domain binds with the highest affinity, but not exclusively, to activating FcγRI on macrophages and DCs (*48*). Interestingly, in C57BL/6JOlaHsd mice, the same model used in this study, the mIgG2a Fc domain conferred superior protection than other IgG isotype Fc domains against blood *Staphylococcus aureus* infection (*50*).

Our results show that hNAVA significantly increased the phagocytic activity of human MDMs upon engaging surface FcRs. Engaging cognate FcRs can trigger multiple immune functions. In agreement with this, stimulation of MDMs with hNAVA prompted the secretion of chemokines and cytokines. Contrary to what we expected, mNAVA, based on mIgG2a, had the opposite effect on phagocytic activity of mouse MDMs, indicating that its effect on vaccination (as adjuvant) could be different from that of hNAVA.

When administering pDNA in vitro and in vivo, reducing the size of the pDNA construct is a crucial factor that favours the efficient transfection of cells (*51*, *52*). For this reason, in our in vivo vaccination experiments we cloned each of the two adjuvants and antigens separately in a commercial size-optimized vaccine vector (429 base pairs). In our first experiment hNAVA boosted HSV-2 gD-specific humoral and T cell-mediated responses. Conversely, mNAVA did not enhance HSV-2 gD responses, coinciding with its inability to enhance phagocytosis in mouse MDMs ex vivo. This indicated that the ex vivo phagocytosis assay was predictive of the boosting effect or lack thereof in mice adjuvanted with hNAVA and mNAVA, respectively. At the same time, because mice receiving either adjuvant were administered a larger amount of pDNA, compared to the non-adjuvanted group, the difference in response between adjuvants groups allows us to discard the notion of a significant innate immune boosting effect due to DNA sensing mechanisms when comparing with the non-adjuvanted group.

Prior to this study, others have explored targeting myeloid cell membrane receptors to modulate their immune function. For instance, DNA vaccine constructs were delivered directly to DCs using vaccine-encoded single chain antibodies against CD205, resulting in increased antigen presentation and vaccine efficacy (*53*). Another study showed that CD205 mAbs facilitated targeting of DCs and uptake of vaccine nanoparticles loaded with Ovalbumin (*54*). Similarly, the activation FcRs in macrophages to induce phagocytosis for therapeutic applications was attained by using engineered photoinducible FcRs to prime macrophages prior to exposure to IgG-labelled targets (*55*). A different way to promote phagocytosis and immune effector functions of macrophages is to prevent the inhibition of macrophage membrane-expressed SIRPα when it binds its ligand CD47 (*56*). This SIRPα-CD47 binding blockade strategy is currently being exploited to develop cancer immunotherapy (*57–59*).

HSV-2 gD-specific T cell responses were more notable in the CD8^+^ T cell compartment where we observed significant overexpression of IFNγ, granzyme B, perforin and membrane CD69 in hNAVA adjuvanted mice. Images of MDMs in contact with hNAVA expressing cells exhibited phagocytosed membrane structures consistent with trogocytosis (small membrane and cell fragments rather than whole cells). Trogocytosis enables and facilitates the exchange of molecules and antigens between immune cells (*60*). Also, in a mouse model, others showed that MHC-I antigen presentation was enhanced in DCs via a phenomenon termed cross-dressing, in turn, prompted by trogocytosis (*61*). In addition, MDMs stimulated ex vivo by hNAVA secreted CXCL10, a chemokine that recruits CD8^+^ T cells via interaction with CXCR3 in both human (*62*) and mouse models (*63*). This effect might have been recapitulated in vivo.

IFNγ expression in CD4^+^ T cells was boosted in spleens from hNAVA adjuvanted mice. Priming of naïve CD4^+^ T cells with antigen epitopes loaded onto MHC-II complexes is a necessary step in establishing CD4^+^ T cell memory (*64*). After capturing antigens in the skin, this antigen presenting function is carried out by dermal DCs which largely possess the capability to migrate to draining lymph nodes (*65*, *66*). In a separate in vivo experiment, we showed that hNAVA delivered to the skin in identical conditions was able to increase membrane expression of MHC-II in mouse skin DCs (CD45^+^CD3e^-^B220^-^CD11b^+^CD11c^+^) at the site of immunization. Together, these data indicate that hNAVA vaccine boosting effect could be exerted, at least in part, by engaging FcRs in DCs.

In contrast, when hNAVA and mNAVA were combined with an RSV-F DNA vaccine, we observed that the boosting effect of hNAVA was recapitulated only for specific RSV-F IgG responses and not for cell-mediated responses. In this case cell mediated responses were measured using a simpler method (ELISPOT) and a later timepoint after the third vaccine dose. Regardless of the influence of these factors on the measured results, hNAVA was, in our experimental setup, less immunogenic in combination with RSV-F than with HSV-2. In infected cells, RSV-F and other RSV proteins are expressed in structures termed filaments on the surface of the cells resulting in a heterogenous localized expression pattern (*67*, *68*). Importantly, a portion of RSV-F is retained inside the cell as evidenced by functional studies that modified its cytoplasmic tail, resulting in significantly increased surface expression (*69*). Likewise, our confocal imaging and flow cytometry detection of the RSV-F vaccine antigen is consistent with the notion that a portion of RSV-F is located inside the cell. Conversely, HSV-1 gD (closely related to our vaccine Ag HSV-2 gD) is efficiently expressed on the plasma membrane and exhibits a more homogenous distribution pattern (*70*). This pattern is also shown in our confocal images for HSV-2 gD. By design, NAVA effects on vaccination should be more pronounced when vaccine antigens are expressed on the cell surface. Therefore, it is plausible that the difference in membrane expression between these two antigens (i.e., RSV-F and HSV-2 gD) has contributed to differing cell-mediated immune results.

This reasoning is in line with experimental evidence that indicates that naive B cells engage more efficiently with particle- or membrane-tethered antigens, compared to their soluble equivalents (*27*, *71*). This engagement can take place between B cells and potentially any cell expressing the antigens (*27*). Artificially constructed liposomes holding human immunodeficiency virus (HIV) and SARS-CoV-2 vaccine antigens onto their surface vastly improved the antibody- and cell-mediated immune responses in mouse and rabbit models (*71*–*73*). Additionally, a recent mRNA vaccine study showed that increasing the degree to which the Varicella Zoster Virus (VZV) glycoprotein E is expressed on the cell membrane elicited better cell-mediated immune responses and equivalent VZV-specific antibody responses (*74*).

In summary, our data provide evidence that the rational design and use of membrane-anchored adjuvants can be utilized to improve current nucleic acid vaccines. Our research targeted FcRs on myeloid cells but, given the vast array of functions and receptors amongst immune cells, future studies could use similar strategies to optimize other vaccines and therapeutics.

## MATERIALS AND METHODS

### Animals and human samples

Six-week-old female and male C57Bl/6JOlaHsd mice were purchased from Envigo RMS S.L., Spain, and maintained according to European and Spanish regulations at the animal research facilities at Universidad Miguel Hernández in Elche, Spain. All animals were fed *ad libitum* with standard chow. Specific approval for all animal uses and procedures in this project was obtained from the university’s animal research ethics committee (ref. 2025-VSC-PEA-0071). To obtain human PBMCs in this study self-rated, healthy individuals provided consent and donated blood samples at the General Hospital in Alicante, Spain. Blood was drawn by registered nurses into standard hospital’s EDTA blood tubes. PBMCs were isolated and stored by the hospital’s bioBank personnel. Specific approval for these procedures was obtained from the hospital’s human ethics committee (ref. 2024-0082). No relevant personal or clinical information was requested from participants.

### Vaccines and mouse immunizations

All antigens and adjuvants for in vivo DNA vaccines were synthesized de novo and cloned into the vector GenCircle^TM^ Double-Stranded DNA (GenScript, Netherlands). Quality-controlled, freeze-dried vaccines were shipped to us and stored at −20 °C until needed. For injections vaccines were resuspended in sterile PBS.

The lower back of mice was shaven under light isoflurane anaesthesia with electric clippers. Skin was wiped with clean tissues soaked in ethanol. Vaccine solutions were brought to room temperature and a volume of 50 µl administered intradermally ensuring that a bleb was formed in all cases.

### Immunofluorescence assays

HEK 293 Cells were transfected with pDNA constructs using Lipofectamine^TM^ 3000 (ThermoFisher Scientific, L3000008, Waltham MA) according to the manufacturer’s instructions. After 48 hours cells were fixed with a 4% paraformaldehyde (PFA) in PBS solution for 20 minutes at 4 °C. PFA was aspirated and the fixed cells were blocked for 30 minutes with a 2% BSA^w/v^, 0.1% ^v/v^ Tween 20 solution in PBS. All primary and secondary antibodies were incubated with fixed cells in the same blocking solution. Excess antibodies were washed with 0.1% ^v/v^ Tween 20 solution in PBS.

For HSV-2 gD and HSV-2 immunostaining in IF and focus forming unit live-virus neutralization assays we used a human polyclonal serum selected for its high titer from a panel of archived HSV seropositive sera at University General Hospital in Elche. For RSV-F staining the B.E.I. resources Anti-RSV human serum (NR-4020) and a goat polyclonal anti-RSV (Merck AB1128) were used as primary antibodies. Secondary antibodies CF647-conjugated goat anti-human IgG (Merck, SAB4600181) and CF488A anti-goat IgG (Merck, SAB4600053) were used depending on the primary Ab used. For direct detection of hNAVA and mNAVA CF647-conjugated goat anti-human IgG and CF647-conjugated goat anti-mouse IgG (Merck, SAB4600182) were used.

### Assessment of RSV-F specific antibody titers

Serum anti-RSV-F IgG antibody titers were determined using a cell-based flow cytometry assay. Briefly, Chinese Hamster Ovary (CHO) cells were cultured in 75 cm^2^ flasks and transiently transfected with 10 µg of the vaccine GenScript plasmid bearing the RSV-F using Lipofectamine 3000 (Invitrogen, USA). After 48 h, cells were harvested using TrypLE ^TM^ Select Enzyme 1X (Gibco, Denmark) and washed once with 10 mL of Minimum Essential Medium (MEM). Cell suspensions were resuspended in phosphate-buffered saline (PBS) and aliquoted into round-bottom, untreated, 96-well plates (100 µL/well). Then, cells were washed and incubated with 100 μL of individual serum samples diluted 1:50 in staining buffer (BD Pharmingen) for 30 min at room temperature. Cells were washed three times and then fixed and permeabilized with 200 μL of Cytofix/Cytoperm solutions (BD Pharmingen) according to the manufacturer’s instructions. Then, same sera dilutions in PermWash solution (BD Pharmingen) were added to the cells for antigen intracellular staining. After incubation, cells were washed with PermWash solution and incubated for 30 min at room temperature with a CF647-conjugated anti-mouse IgG secondary antibody diluted 1:200 in PermWash solution. Finally, cells were washed and samples resuspended in staining buffer before data acquisition with a FACSDiva-controlled BD FACSCanto II. Data were analysed in FlowJo 10.10.1.

### HSV-2 focus reduction neutralization assay

HSV-2-neutralizing activity in mouse sera was evaluated in MRC-5 human lung fibroblasts (ATCC CCL-171; ATCC, Manassas, VA, USA). Cells were seeded in 384-well plates (Thermo Fisher Scientific, Roskilde, Denmark) at 4 × 103 cells per well in 40 µL of Minimum Essential Medium Eagle (MEM; Sigma-Aldrich, St. Louis, MO, USA) supplemented with 10% heat-inactivated fetal bovine serum (FBS; Gibco, Thermo Fisher Scientific, Paisley, UK), 100 U/mL penicillin (Gibco, Thermo Fisher Scientific, Grand Island, NY, USA), 100 µg/mL streptomycin (Gibco, Thermo Fisher Scientific, Grand Island, NY, USA), and 2 mM L-glutamine (Gibco, Thermo Fisher Scientific, Grand Island, NY, USA). Sera collected from immunized mice at day 60 post-prime and from naïve, non-immunized mice were analysed. Sera were initially diluted 1:10 in MEM 2% FBS, followed by twofold serial dilutions to 1:1,280. HSV-2 (ATCC 2011-4, LGC Standards Spain), previously propagated in MRC-5 cells and titrated to a stock concentration of 1.5 × 105 focus-forming units (FFU)/mL, was diluted in MEM 2% FBS to yield approximately 45 FFU per well. Then, equal volumes of each serum dilution and diluted HSV-2 (40 µL each; 1:1, v/v) were mixed in a separate plate and incubated for 45 min at 37 °C and 5% CO₂. Final serum dilutions in the neutralization mixture ranged from 1:20 to 1:2,560. Following preincubation, serum–virus mixtures were transferred in duplicate to MRC-5 monolayers and incubated for 6 h at 37 °C and 5% CO₂. Virus-only and uninfected cell-only wells were included as controls. Then, the culture medium was removed and cells were fixed with 4% paraformaldehyde (PFA; Thermo Fisher Scientific, Waltham, MA, USA) in phosphate-buffered saline (PBS; Sigma-Aldrich, St. Louis, MO, USA) for 15 min on ice and with 100% methanol (PanReac AppliChem, Barcelona, Spain) for an additional 15 min on ice. Cells were subsequently washed four times with PBS to remove residual fixative.

For immunofluorescence detection, cells were blocked for 30 min at RT with PBS containing 2% bovine serum albumin (BSA; Sigma-Aldrich, St. Louis, MO, USA) and 0.1% Tween-20 (Sigma-Aldrich, St. Louis, MO, USA). Then, cells were incubated with an anti-HSV primary antibody (described in IF method) diluted 1:1,000 for 90 min at RT. After washing with PBS containing 0.1% Tween-20 (PBS-T), cells were incubated with CF647-conjugated goat anti-mouse IgG (H+L) antibody (Sigma-Aldrich, St. Louis, MO, USA) diluted 1:1,000 for 1 h at RT. Plates were washed with PBS-T four times before image acquisition. Fluorescent HSV-2-positive foci were imaged using the IN Cell Analyzer 6000 (GE Healthcare, Issaquah, WA, USA) with a 20× objective, acquiring four fields covering the entire well. Images were processed in Fiji software (ImageJ 1.54p; National Institutes of Health, Bethesda, MD, USA) using a custom macro for automated focus counting. Focus counts from duplicate wells were averaged, and neutralization was calculated according to equation (1), where F̅_serum and F̅_virus represent the mean numbers of HSV-2-positive foci in serum-containing wells and virus-only control wells.

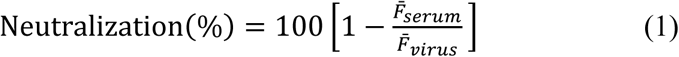

The custom ImageJ macro used for automated quantification of HSV-2-positive foci is available from the corresponding author upon request.

### Splenocyte isolation and processing

HSV-2- and RSV-immunized mice were anesthetized with isoflurane and euthanized by cervical dislocation at indicated times. Spleens were aseptically excised and transferred to ice-cold Hank’s balanced salt solution (HBSS; Gibco, Thermo Fisher Scientific, Waltham, MA, USA) supplemented with 1 mM EDTA (Merck, Burlington, MA, USA) and 1% FBS. Spleens were cut into small pieces and dissociated through a 70-µm nylon cell strainer (Corning Life Sciences, Tewksbury, MA, USA) using a sterile syringe plunger to obtain single-cell suspensions. Cells were resuspended in cold HBSS supplemented with 1 mM EDTA and 1% FBS and centrifuged at 300 × g for 10 min at 4 °C. Collected cells were washed twice with PBS containing 1 mM EDTA and 1% FBS under the same centrifugation conditions.

Erythrocytes were then lysed by resuspending the cell pellet in 3 mL of RBC lysis buffer (Invitrogen, Thermo Fisher Scientific, Carlsbad, CA, USA) for 5 min on ice. Lysis was stopped by adding cold PBS with 1 mM EDTA and 1% FBS, followed by a further wash under the same centrifugation conditions. Splenocytes were then resuspended in complete RPMI 1640 medium (cRPMI; Cytiva, Logan, UT, USA) supplemented with 10% FBS, 100 U/mL penicillin, 100 µg/mL streptomycin, and 2 mM L-glutamine. Cell concentrations were determined, and splenocytes concentration adjusted as required.

### HSV-2-specific activation-induced marker (AIM) assay

Splenocytes were seeded at 1 × 106 cells per well in 100 µL of cRPMI in 96-well round-bottom plates (Thermo Fisher Scientific, Roskilde, Denmark) and stimulated with 2 µg/mL of PepMix^TM^ HSV2 gD (JPT peptides, Berlin, Germany) in DMSO (Sigma-Aldrich, St. Louis, MO) for 24 h at 37 °C and 5% CO₂. Equivolumetric DMSO was used as the vehicle control, whereas phytohemagglutinin-M (11082132001, Roche, Madrid, Spain) at 10 µg/mL was used as a positive control. After 24 h of stimulation, GolgiPlug^TM^ (BD Biosciences, San Diego, CA, USA) was added at 1 µg/mL, and cells were incubated for an additional 4 h at 37 °C. Following stimulation, cells were washed with additive-free RPMI and stained for viability with Cell-ID cisplatin (Standard BioTools, South San Francisco, CA, USA) for 5 min at room temperature. Cisplatin labelling was quenched with Stain Buffer (BD Biosciences, San Diego, CA, USA), followed by two washes. Cells were then incubated with mouse FcR blocking reagent (Miltenyi Biotec, Bergisch Gladbach, Germany; dilution 1:1,000) for 10 min at room temperature and subsequently stained with the surface metal-conjugated antibody cocktail targeting CD45, CD3e, CD4, CD8α, B220, CD25, and CD69 for 30 min at room temperature. After two washes with staining buffer, cells were incubated with BD Cytofix/Cytoperm fixation/permeabilization solution (BD Biosciences, San Diego, CA, USA) for 20 min at 4 °C and incubated overnight at 4 °C with the intracellular metal-conjugated antibody cocktail targeting IFN-γ, granzyme B (GZMB), and perforin-1 (PRF1). Cells were then washed with BD Perm/Wash buffer (BD Biosciences, San Diego, CA, USA) and labelled with Cell-ID Intercalator-Ir (Standard BioTools, South San Francisco, CA, USA) for 1 h at room temperature. Samples were subsequently stored at −80 °C. On the day of acquisition, samples were thawed, washed three times with Perm/Wash buffer, and resuspended in 100 µL of Maxpar cell acquisition solution (CAS) Plus (Standard BioTools, South San Francisco, CA, USA). The complete mass cytometry antibody panel, including target, clone, metal isotope, manufacturer, and catalogue number, is provided in Supplementary Table S1.

Samples were acquired on a CyTOF XT mass cytometer (Standard BioTools, South San Francisco, CA, USA), with approximately 2 × 105 events recorded per sample, and data were analysed using FlowJo 10.10.1 (BD Life Sciences, Ashland, OR, USA).

### RSV-specific IFN-γ ELISpot

Splenocytes were plated in duplicate at 2.5 × 105 cells per well in 100 µL of cRPMI and stimulated with PepMix^TM^ HRSVA (JPT peptides, Berlin, Germany) at a final concentration of 2 µg/mL for 36 h at 37 °C and 5% CO₂. Splenocytes obtained from naïve, non-immunized mice and stimulated under the same conditions served as negative biological controls, whereas PHA at 10 µg/mL was used as a positive control.

Following stimulation, plates were washed five times with PBS. IFN-γ-producing cells were subsequently detected by ELISpot Plus: Mouse IFN-γ (ALP) kit (Mabtech AB, Nacka Strand, Sweden) according to the manufacturer’s protocol. Briefly, plates were incubated for 2 h at room temperature with the biotinylated anti-mouse IFN-γ detection antibody (clone R4-6A2), followed by streptavidin–alkaline phosphatase for 1 h at room temperature. Spots were developed using BCIP/NBT-plus substrate until distinct signals were visible, after which colour development was stopped by extensive washing with water. Plates were allowed to dry and analysed using a Mabtech ASTOR 2 ELISpot reader and Mabtech Apex software (Mabtech AB, Nacka Strand, Sweden).

### Skin tissue dissociation and mass cytometry analysis

Mice received paired intradermal injections in the lower dorsal skin, with hNAVA (20 µg in 100 µL) administered on the left side and 100 µL PBS administered on the right site. Injection sites were marked using a fine-tip animal marking pen (Fine Science Tools, Foster City, CA, USA). 24 hours after injection, an approximately 8 × 8 mm to 1 cm² skin area surrounding each marked site was excised and transferred to 5 mL of cold HBSS 1% FBS. Skin samples were minced using sterile scalpels and scissors and washed with 5 mL of non-supplemented HBSS.

Tissue fragments were enzymatically dissociated in 2.5 mL of HBSS containing collagenase type IV (Gibco, Thermo Fisher Scientific, Grand Island, NY, USA; dilution 1:500) and Benzonase nuclease (50 U/mL; Merck KGaA, Darmstadt, Germany) for 90 min at 37 °C with agitation. Dispase I (Sigma-Aldrich, St. Louis, MO, USA) was then added to a final concentration of 0.6 U/mL, and digestion was continued for an additional 30 min under the same conditions. Cell suspensions were washed twice with 5 mL additive-free RPMI and passed through a 70-µm nylon cell strainer to obtain single-cell suspensions. Cells were then seeded at 1 × 106 cells in 100 µL of additive-free RPMI per well in 96-well round-bottom plates. Mass cytometry staining and acquisition were then performed as described above with few modifications. No Brefeldin A treatment and intracellular antibody staining were performed. Briefly, cells were viability-labelled with cisplatin, subjected to FcR blockade, and stained with a metal-conjugated surface antibody cocktail comprising MHC-II (I-A/I-E), CD11b, CD14, F4/80, CD11c, CD86, CD45, CD3e, and B220 (Standard BioTools, South San Francisco, CA, USA) (Supplementary Table S2) for 30 min at room temperature. Subsequent fixation, iridium-based DNA labelling, sample storage, and preparation for acquisition were performed as described above. Samples were acquired on a CyTOF XT mass cytometer and data were analysed with FlowJo 10.10.1.

### Human and mouse monocyte-derived macrophage cultures

PBMCs and splenocytes were used as a source for monocytes to obtain human and mouse MDM cultures, respectively. Briefly, cells were resuspended and plated in 48-well plates in RPMI-1640 medium (SH30096.01, Cytiva, Wilmington, US) supplemented with 10% heat-inactivated fetal bovine serum, 100 U/mL penicillin, 100 µg/mL streptomycin, and 2 mM L-glutamine. After one hour, non-adherent cells were washed with PBS resulting in enriched monocyte cultures. Recombinant, species-specific macrophage colony stimulating factor (576402 and 574802, BioLegend, Amsterdam, Netherlands) were added to cultures at 40 ng/ml and incubated for 7 days. After 7 days, cells had differentiated and were ready for subsequent assays.

### Statistical analysis

All ex vivo experiments were done with biological replicates, that is, healthy donors for PBMCs to generate human MDMs or mice to generate mouse MDMs. Ex vivo data was analysed assuming a non-Gaussian distribution of data and using non-parametric statistical tests (e.g., Wilcoxon test). Numbers of biological replicates are indicated in each figure. All in vivo experiments contained same number of female and male mice. Sample size (from 5 to 8) was adequate according to the resource equation method (*75*) used in similar studies (*76*). When two or more parameters were involved in comparisons (e.g., treatment and sex or treatment and time) mixed-effects models or two-way ANOVA tests were applied. ELISA data was measured in duplicate for each serum and dilution. Area under the curve (AUC) values were calculated using preimmunization sera absorbance values as baseline. Serum live-virus neutralization assay measurements were done in duplicate for each mouse and dilution. The average number of foci/well of virus samples incubated with same dilutions of preimmunization sera were set as positive control and the assay was optimized to have at least 45 foci/well in a 384-well plate format. Mean values were used for graphing and analysis. At least 20,000 events/cells were collected for each serum sample tested in RSV-F cell-based ELISA assay. To calculate MRFI, data was normalized by average MFI produced by preimmunization sera samples. In AIM assays, 1 M splenocytes were processed per mouse and treatment and 200,000 events collected for CyTOF analysis when possible. ELISpot data was measured in duplicate for each mouse and mean values used for graphing and statistical analysis. All cytometry data was gated, and frequency of cells and marker-associated signal intensity calculated and plotted with FlowJo 10.10.1 (BD). All other statistical analysis and graphs were done in GraphPad Prism 11.0.2 (GraphPad Software by Dotmatics, MA, US).

## Acknowledgments

We thank Prof. Branka Grubor-Bauk for providing advice and invaluable mentoring in years prior to this project and Dr Enrique Rodríguez Cañas for assisting with scanning electron microscopy images of MDM cultures.

The following reagent was obtained through BEI Resources, NIAID, NIH: Human Reference Antiserum to Respiratory Syncytial Virus, NR-4020.

## Funding

Generalitat Valenciana Plan GenT (2022) grant CIDEXG/2022/40 (P.G.V)

Instituto de Investigación, Desarrollo e Innovación en Biotecnología Sanitaria de Elche (IDiBE), Universidad Miguel Hernández de Elche, in-kind contributions (P.G.V).

## Author contributions

Conceptualization: P.G.V.

Methodology: M.S.M., E.J.G., M.R.C., P.G.V.

Investigation: M.S.M., E.J.G., P.G.V.

Data curation: M.S.M., P.G.V.

Formal analysis: M.S.M., E.J.G., M.R.C., P.G.V.

Writing—original draft: M.S.M., E.J.G., P.G.V.

Writing—review & editing: M.S.M., P.G.V. Project administration: P.G.V.

Supervision: P.G.V. Funding acquisition: P.G.V.

## Data, code, and materials availability

All the data required to evaluate and reproduce the results presented in this paper are included within the paper and/or the Supplementary Materials. Additional raw files can be made available upon request (contact corresponding author). The ImageJ macro used for image analysis is available from the corresponding author upon request. This study did not generate any unique materials besides the novel adjuvant sequences.

## REFERENCES

1. M. A. Strassburg, The global eradication of smallpox. Am J Infect Control 10, 53–59 (1982).

2. A. J. Pollard, E. M. Bijker, A guide to vaccinology: from basic principles to new developments. Nat Rev Immunol 21, 83–100 (2021).

3. N. Doria-Rose, S. Suthar Mehul, M. Makowski, S. O’Connell, B. McDermott Adrian, B. Flach, E. Ledgerwood Julie, R. Mascola John, S. Graham Barney, C. Lin Bob, S. O’Dell, D. Schmidt Stephen, T. Widge Alicia, V.-V. Edara, J. Anderson Evan, L. Lai, K. Floyd, G. Rouphael Nadine, V. Zarnitsyna, C. Roberts Paul, M. Makhene, W. Buchanan, J. Luke Catherine, H. Beigel John, A. Jackson Lisa, M. Neuzil Kathleen, H. Bennett, B. Leav, J. Albert, P. Kunwar, Antibody Persistence through 6 Months after the Second Dose of mRNA-1273 Vaccine for Covid-19. New England Journal of Medicine 384, 2259–2261 (2021).

4. U. Sahin, A. Muik, I. Vogler, E. Derhovanessian, L. M. Kranz, M. Vormehr, J. Quandt, N. Bidmon, A. Ulges, A. Baum, K. E. Pascal, D. Maurus, S. Brachtendorf, V. Lörks, J. Sikorski, P. Koch, R. Hilker, D. Becker, A.-K. Eller, J. Grützner, M. Tonigold, C. Boesler, C. Rosenbaum, L. Heesen, M.-C. Kühnle, A. Poran, J. Z. Dong, U. Luxemburger, A. Kemmer-Brück, D. Langer, M. Bexon, S. Bolte, T. Palanche, A. Schultz, S. Baumann, A. J. Mahiny, G. Boros, J. Reinholz, G. T. Szabó, K. Karikó, P.-Y. Shi, C. Fontes-Garfias, J. L. Perez, M. Cutler, D. Cooper, C. A. Kyratsous, P. R. Dormitzer, K. U. Jansen, Ö. Türeci, BNT162b2 vaccine induces neutralizing antibodies and poly-specific T cells in humans. Nature 595, 572–577 (2021).

5. J. Goswami, J. F. Cardona, D. C. Hsu, A. K. Simorellis, L. Wilson, R. Dhar, J. E. Tomassini, X. Wang, A. Kapoor, A. Collins, V. Righi, L. Lan, J. Du, H. Zhou, S. K. Stoszek, C. A. Shaw, C. Reuter, E. Wilson, J. M. Miller, R. Das, A. Akinsola, R. Anderson, S. Aymar, J. Beckes, R. Bell, G. Berman, D. Bernard, P. Bradley, A. Brosz, J. Cardona, M. Carlson, J. Caso, L. Chu, N. Clarke, L. De La Cruz, D. DeAtkine, J. Downey, D. Eagerton, B. Elsaadi, D. Ensz, I. Espinosa-Fernandez, B. Essink, D. Fitz-Patrick, S. Fussell, V. Kalen, C. Kennelly, M. Kutner, D. Logan, D. Lorch, J. Meyer, M. Navarro, R. Patel, S. Patel, L. Reyes, F. Siddiqui, J. Soufer, C. Thompson, A. Akinsola, F. Amin, R. Anderson, S. Aymar, J. Beckes, R. Bell, G. Berman, K. Blad, P. Bradley, A. Brosz, J. Cardona, M. Carlson, J. Caso, L. Chu, N. Clarke, L. De La Cruz, J. Downey, D. Eagerton, D. Ensz, I. Espinosa-Fernandez, B. Essink, S. Fussell, C. Harper, B. Heller, R. Jenders, V. Kalen, C. Kennelly, M. Kleiner, M. Kutner, D. Logan, D. Lorch, O. Marquez-Mendoza, J. Meyer, J. Morris, B. Myneni, M. Navarro, H. Nguyen, A. Paliwal, N. Parikh, R. Patel, S. Patel, K. Pearce, S. Pervaiz, B. Peterson, M. Peterson, A. Pirani, L. Reyes, W. Sanchez, F. Siddiqui, J. Soufer, C. Thompson, A. Vutikullird, D. Ward, Safety and immunogenicity of mRNA-1345 RSV vaccine coadministered with an influenza or COVID-19 vaccine in adults aged 50 years or older: an observer-blinded, placebo-controlled, randomised, phase 3 trial. Lancet Infect. Dis. 25, 411–423 (2025).

6. A. O. Aliprantis, S. C. A, G. Paul, F. Nicholas, R. R. A, C. Xin, L. Wen, S. J. R, S. C. J, L. Heather, C. K. S, S. D. S, W. C. J, S. Igor, L. Eseng, Z. Tal, E. A. S, L. and Panther, A phase 1, randomized, placebo-controlled study to evaluate the safety and immunogenicity of an mRNA-based RSV prefusion F protein vaccine in healthy younger and older adults. Hum. Vaccin. Immunother. 17, 1248–1261 (2021).

7. C. K. P. Mok, C. Chen, S. Zhao, Y. Sun, K. Yiu, T.-O. Chan, H.-L. Lai, K. C. Lai, K. M. Lau, K. C. Ling, K. K. P. Chan, S. S. Ng, F. W. Ko, M. Peiris, D. S. Hui, Omicron BA.1-specific T-cell responses in adults vaccinated with CoronaVac or BNT162b2 in Hong Kong: an observational cohort study. Lancet Microbe 4, e418–e430 (2023).

8. A. Wiedemann, E. Lhomme, M. Huchon, E. Foucat, M. Bérerd-Camara, L. Guillaumat, M. Yaradouno, J. Tambalou, C. Rodrigues, A. Ribeiro, A. H. Béavogui, C. Lacabaratz, R. Thiébaut, L. Richert, Y. Lévy, J. Aboulhab, M. Aguirre-MacKenzie, P. Akoo, E. Akpa, R. Akpata, S. Albert, B. M. Ale, S. Alimamy-Bangura, P. Andong, B. C. Andrews, S. Anoma, N. Atri, A. Augier, K. Awuondo, A. Ayouba, M. Badio, A. Bagayoko, A. Balde, J. Balssa, L. M. Bangura, K. Barrington, E. B. de Saint Fare, B. Baseler, A. Bauder, C. Bauduin, L. Bawo, A. H. Beavogui, M. Belson, S. Ben-Farhat, M. Bererd, N. Bernaud, T. Beyslow, N. Biai, J. Billioux, S. Billouin-Frazier, B. Binachon, J. Blie, V. Bockstal, P. Boison, F. Bolay, A. Boly, R. E. Bonawitz, A.-G. Borg, S. Bosompem, C. Bozman, T. Brady, S. Browne, R. Bullis, B. Cagniard, K. Cahill, Y. Cai, A. A. Camara, A. K. Camara, A. M. Camara, A. Campagne, C. Campion, A. Cantan, J. Cash, S. P. Chai, F. Chambelin, M. Chea, G. Chêne, E. Choi, M. Chouinard, F. Chung, L. Chung, S. Ciancia, P. N. Cisse, E. Cline-Cole, C. Colin, B.-A. Coller, D. S. Conde, K. Cone, L. Connor, N. Connor, J. B. Cooper, S. Couffin-Cardiergues, F. Coulibaly, M. Coulibaly, P. Crew, S. Dabakuyo-Yonli, D. Dabitao, T. Damerval, B. Davis, G. F. Deen, E. Dekeyster, J.-F. Delfraissy, C. Delmas, M. Diakite, A. Diallo, F. A. Diallo, M. S. Diallo, A. Diarra, S. Diarra, O. Diawara, B. Dighero-Kemp, S. Diop, W. Diouf, S. Dixit, B. Djenabou, L. Doepel, E. D’Ortenzio, S. Doumbia, M. M. Doumbia, M. Douoguih, N. Dozier, N. D. Cauwelaert, A. DuChêne, M. Duvenhage, R. Eckes, E. Elliott, L. Enria, H. Espérou, C. Etienne, A. Eyler, L. Fakoli, M. Fallah, M.-A. Fauvel, S. Faye, J. Fayiah, S. Fleck, V. Fofana, K. F. Tchos, K. Franklin, D. Fusco, A. Gaddah, M. Gaignet, K. Gallagher, J. Gardner, H. Gichini, J. G. Gozalbes, G. Grandits, M. Gray, B. Greenwood, N. Grobler, R. Gross, L. Grue, B. Grund, O. Guindo, S. Gupta, F. Haidara, B. Hamzé, E. Hancox, J.-C. Hébert, J. Hendriks, P. Hensley, L. Hensley, B. Herpin, E. Higgs, T. Hilton, M. Hneino, T.-A. Höeltermannl, H. P. Holley, M. Hoover, N. Howard, M. Hughes, D. Ilo, S. Irvine, D. Ishola, Y. Jato, M. Joe, M. Johnson, A. S. Kaba, J. Kagan, K. Kallon, M. Kamara, M. Kante, J. Katoudi, C. M. Keita, S. Keita, S. Keita, S. B. Kennedy, B. Keshinro, H. Kiawu, M. Kieh, B. Killinger, M. Kinda, M. Kirchoff, G. Kocher, M. Kodio, B. Kohn, L. Koivogui, R. Kojan, C. F. Kolié, J. S. Kolié, D. Kollie, S. Kopka, B. Koroma, D. Kowuor, C. Kpayieli-Freeman, L. Kwast, C. Lacabaratz, B. Lacarra, L. Lambert, C. Lambeth, S. Lancrey-javal, H. C. Lane, S. Langba, B. Lawal, A. W.-T. Lee, S. Lee, S. Lees, A. Lefevre, B. Leigh, F. Lemarcis, Y. Lévy, C. Levy-Marchal, M. Leyssen, E. Lhomme, J. Liang, M. Linga, K. Liu, B. Lowe, J. Lysander, I. Mahamadou, I. Maljkovic-Berry, M. Mambiah, D. Manno, J. Marchand, L. Marron, M. B. F. Massaquoi, L. Masson, C. Matard, S. Mazur, J. McCullough, K. McFadyen, C. McLean, N. Mercier, P. Michavila, T. Miller, N. P. Millimouno, A. Miranda, S. Mohamed, T. Mooney, D. Muamba, J. Mulbah, R. L. Ndamenyaa, J. Neaton, D. Neboua, M. Nelson, K. Newell, V. Nguyen, Y. Njie, W. Njoh, A. Novotney-Barry, M. Onorato, U. Onwuchekwa, S. Orsega, I. Ortega-Perez, C. Osborne, T. Otieno, D. Oulaï, S. Patel, D. Peart, M. Peeters, J. Pettitt, N. Peiffer-Smadja, R. Phillips, J. Pierson, P. Piot, M. Piziali, S. Pong, E. Postnikova, C. Proffitt, A. Quach, S. Quigley, N. Randunu, L. Richert, P. Rivière, C. Robinson, C. Roy, A. F. Russell, P. Sahr, K. Saliba, M. Samai, S. Samake, J. Sandrus, I. Sanogo, Y. S. Sarro, S. Sawadogo, S. Sayadi, M. Schvartz, C. Schwimmer, F. Secka, team the Prevac study, Long-term cellular immunity of vaccines for Zaire Ebola Virus Diseases. Nat. Commun. 15, 7666 (2024).

9. A. W. Sylwester, B. L. Mitchell, J. B. Edgar, C. Taormina, C. Pelte, F. Ruchti, P. R. Sleath, K. H. Grabstein, N. A. Hosken, F. Kern, J. A. Nelson, L. J. Picker, Broadly targeted human cytomegalovirus-specific CD4+ and CD8+ T cells dominate the memory compartments of exposed subjects. J Exp Med 202, 673–685 (2005).

10. A. Jozwik, M. S. Habibi, A. Paras, J. Zhu, A. Guvenel, J. Dhariwal, M. Almond, E. H. C. Wong, A. Sykes, M. Maybeno, J. Del Rosario, M.-B. Trujillo-Torralbo, P. Mallia, J. Sidney, B. Peters, O. M. Kon, A. Sette, S. L. Johnston, P. J. Openshaw, C. Chiu, RSV-specific airway resident memory CD8+ T cells and differential disease severity after experimental human infection. Nat. Commun. 6, 10224 (2015).

11. P. Garcia-Valtanen, C. M. Hope, M. G. Masavuli, A. E. L. Yeow, H. Balachandran, Z. A. Mekonnen, Z. Al-Delfi, A. Abayasingam, D. Agapiou, A. O. Stella, A. Aggarwal, G. Bouras, J. Gummow, C. Ferguson, S. O’Connor, E. M. McCartney, D. J. Lynn, G. Maddern, E. J. Gowans, B. A. J. Reddi, D. Shaw, C. Kok-Lim, M. R. Beard, D. Weiskopf, A. Sette, S. G. Turville, R. A. Bull, S. C. Barry, B. Grubor-Bauk, SARS-CoV-2 Omicron variant escapes neutralizing antibodies and T cell responses more efficiently than other variants in mild COVID-19 convalescents. Cell Rep Med 3, 100651 (2022).

12. R. Hadinegoro Sri, L. Arredondo-García Jose, R. Capeding Maria, C. Deseda, T. Chotpitayasunondh, R. Dietze, H. I. Hj Muhammad Ismail, H. Reynales, K. Limkittikul, M. Rivera-Medina Doris, N. Tran Huu, A. Bouckenooghe, D. Chansinghakul, M. Cortés, K. Fanouillere, R. Forrat, C. Frago, S. Gailhardou, N. Jackson, F. Noriega, E. Plennevaux, T. A. Wartel, B. Zambrano, M. Saville, Efficacy and Long-Term Safety of a Dengue Vaccine in Regions of Endemic Disease. New England Journal of Medicine 373, 1195–1206.

13. P. D. Griffiths, A. Stanton, E. McCarrell, C. Smith, M. Osman, M. Harber, A. Davenport, G. Jones, D. C. Wheeler, J. O’Beirne, D. Thorburn, D. Patch, C. E. Atkinson, S. Pichon, P. Sweny, M. Lanzman, E. Woodford, E. Rothwell, N. Old, R. Kinyanjui, T. Haque, S. Atabani, S. Luck, S. Prideaux, R. S. Milne, V. C. Emery, A. K. Burroughs, Cytomegalovirus glycoprotein-B vaccine with MF59 adjuvant in transplant recipients: a phase 2 randomised placebo-controlled trial. Lancet 377, 1256–1263 (2011).

14. T. Nolan, C. Fortanier Alexandre, B. Leav, A. Põder, C. Bravo Lulu, T. Szymański Henryk, M. Heeringa, W. Vermeulen, V. Matassa, I. Smolenov, M. Edelman Jonathan, Efficacy of a Cell-Culture–Derived Quadrivalent Influenza Vaccine in Children. New England Journal of Medicine 385, 1485–1495 (2021).

15. J. Pattyn, G. Hendrickx, A. Vorsters, P. Van Damme, Hepatitis B Vaccines. J Infect Dis 224, S343–s351 (2021).

16. E. Wilson, J. Goswami, A. H. Baqui, P. A. Doreski, G. Perez-Marc, K. Zaman, J. Monroy, C. J. A. Duncan, M. Ujiie, M. Ramet, L. Perez-Breva, A. R. Falsey, E. E. Walsh, R. Dhar, L. Wilson, J. Du, P. Ghaswalla, A. Kapoor, L. Lan, S. Mehta, R. Mithani, C. A. Panozzo, A. K. Simorellis, B. J. Kuter, F. Schodel, W. Huang, C. Reuter, K. Slobod, S. K. Stoszek, C. A. Shaw, J. M. Miller, R. Das, G. L. Chen, R. S. V. S. G. Conquer, Efficacy and Safety of an mRNA-Based RSV PreF Vaccine in Older Adults. N Engl J Med 389, 2233–2244 (2023).

17. V.-V. Edara, B. A. Pinsky, M. S. Suthar, L. Lai, M. E. Davis-Gardner, K. Floyd, M. W. Flowers, J. Wrammert, L. Hussaini, C. R. Ciric, S. Bechnak, K. Stephens, B. S. Graham, E. Bayat Mokhtari, P. Mudvari, E. Boritz, A. Creanga, A. Pegu, A. Derrien-Colemyn, A. R. Henry, M. Gagne, D. C. Douek, M. K. Sahoo, M. Sibai, D. Solis, R. J. Webby, T. Jeevan, T. P. Fabrizio, Infection and Vaccine-Induced Neutralizing-Antibody Responses to the SARS-CoV-2 B.1.617 Variants. New England Journal of Medicine 385 (2021).

18. A. Khobragade, S. Bhate, V. Ramaiah, S. Deshpande, K. Giri, H. Phophle, P. Supe, I. Godara, R. Revanna, R. Nagarkar, J. Sanmukhani, A. Dey, T. M. C. Rajanathan, K. Kansagra, P. Koradia, Efficacy, safety, and immunogenicity of the DNA SARS-CoV-2 vaccine (ZyCoV-D): the interim efficacy results of a phase 3, randomised, double-blind, placebo-controlled study in India. The Lancet 399 (2022).

19. P. Polack Fernando, J. Thomas Stephen, N. Kitchin, J. Absalon, A. Gurtman, S. Lockhart, L. Perez John, G. Pérez Marc, D. Moreira Edson, C. Zerbini, R. Bailey, A. Swanson Kena, S. Roychoudhury, K. Koury, P. Li, V. Kalina Warren, D. Cooper, W. Frenck Robert, L. Hammitt Laura, Ö. Türeci, H. Nell, A. Schaefer, S. Ünal, B. Tresnan Dina, S. Mather, R. Dormitzer Philip, U. Şahin, U. Jansen Kathrin, C. Gruber William, Safety and Efficacy of the BNT162b2 mRNA Covid-19 Vaccine. New England Journal of Medicine 383, 2603–2615 (2020).

20. R. Baden Lindsey, M. El Sahly Hana, B. Essink, K. Kotloff, S. Frey, R. Novak, D. Diemert, A. Spector Stephen, N. Rouphael, C. B. Creech, J. McGettigan, S. Khetan, N. Segall, J. Solis, A. Brosz, C. Fierro, H. Schwartz, K. Neuzil, L. Corey, P. Gilbert, H. Janes, D. Follmann, M. Marovich, J. Mascola, L. Polakowski, J. Ledgerwood, S. Graham Barney, H. Bennett, R. Pajon, C. Knightly, B. Leav, W. Deng, H. Zhou, S. Han, M. Ivarsson, J. Miller, T. Zaks, Efficacy and Safety of the mRNA-1273 SARS-CoV-2 Vaccine. New England Journal of Medicine 384, 403–416 (2021).

21. K. A. Kraynyak, E. Blackwood, J. Agnes, P. Tebas, M. Giffear, D. Amante, E. L. Reuschel, M. Purwar, A. Christensen-Quick, N. Liu, V. M. Andrade, M. C. Diehl, S. Wani, M. Lupicka, A. Sylvester, M. P. Morrow, P. Pezzoli, T. McMullan, A. J. Kulkarni, F. I. Zaidi, D. Frase, K. Liaw, T. R. F. Smith, S. J. Ramos, J. Ervin, M. Adams, J. Lee, M. Dallas, A. Shah Brown, J. E. Shea, J. J. Kim, D. B. Weiner, K. E. Broderick, L. M. Humeau, J. D. Boyer, M. P. Mammen, SARS-CoV-2 DNA Vaccine INO-4800 Induces Durable Immune Responses Capable of Being Boosted in a Phase 1 Open-Label Trial. J Infect Dis 225, 1923–1932 (2022).

22. E. Wilson, J. Goswami, H. Baqui Abdullah, A. Doreski Pablo, G. Perez-Marc, K. Zaman, J. Monroy, J. A. Duncan Christopher, M. Ujiie, M. Rämet, L. Pérez-Breva, R. Falsey Ann, E. Walsh Edward, R. Dhar, L. Wilson, J. Du, P. Ghaswalla, A. Kapoor, L. Lan, S. Mehta, R. Mithani, A. Panozzo Catherine, K. Simorellis Alana, J. Kuter Barbara, F. Schödel, W. Huang, C. Reuter, K. Slobod, K. Stoszek Sonia, A. Shaw Christine, M. Miller Jacqueline, R. Das, L. Chen Grace, Efficacy and Safety of an mRNA-Based RSV PreF Vaccine in Older Adults. New England Journal of Medicine 389, 2233–2244 (2023).

23. B. Pulendran, P. S. Arunachalam, D. T. O’Hagan, Emerging concepts in the science of vaccine adjuvants. [Preprint] (2021). 10.1038/s41573-021-00163-y.

24. E. C. Lavelle, C. P. McEntee, Vaccine adjuvants: Tailoring innate recognition to send the right message. [Preprint] (2024). 10.1016/j.immuni.2024.03.015.

25. N.-N. Huang, S.-B. Han, I.-Y. Hwang, J. H. Kehrl, B Cells Productively Engage Soluble Antigen-Pulsed Dendritic Cells: Visualization of Live-Cell Dynamics of B Cell-Dendritic Cell Interactions. The Journal of Immunology 175, 7125–7134 (2005).

26. E. A. Koppel, C. W. Wieland, V. C. van den Berg, M. Litjens, S. Florquin, Y. van Kooyk, T. van der Poll, T. B. Geijtenbeek, Specific ICAM-3 grabbing nonintegrin-related 1 (SIGNR1) expressed by marginal zone macrophages is essential for defense against pulmonary Streptococcus pneumoniae infection. Eur J Immunol 35, 2962–2969 (2005).

27. F. D. Batista, D. Iber, M. S. Neuberger, B cells acquire antigen from target cells after synapse formation. Nature 411, 489–494 (2001).

28. P. Schriek, A. C. Ching, N. S. Moily, J. Moffat, L. Beattie, T. M. Steiner, L. M. Hosking, J. M. Thurman, V. M. Holers, S. Ishido, M. H. Lahoud, I. Caminschi, W. R. Heath, J. D. Mintern, J. A. Villadangos, Marginal zone B cells acquire dendritic cell functions by trogocytosis. Science (1979). 375 (2022).

29. P. Schriek, J. A. Villadangos, Trogocytosis and cross-dressing in antigen presentation. Curr Opin Immunol 83, 102331 (2023).

30. Z. K. Indik, J. G. Park, S. Hunter, A. D. Schreiber, Structure/function relationships of Fc gamma receptors in phagocytosis. Semin Immunol 7, 45–54 (1995).

31. S. Bournazos, A. Gupta, J. V Ravetch, The role of IgG Fc receptors in antibody-dependent enhancement. Nat Rev Immunol 20, 633–643 (2020).

32. J. A. Swanson, A. D. Hoppe, The coordination of signaling during Fc receptor-mediated phagocytosis. J Leukoc Biol 76, 1093–1103 (2004).

33. N. Kern, R. Dong, S. M. Douglas, R. D. Vale, M. A. Morrissey, Tight nanoscale clustering of fcγ receptors using dna origami promotes phagocytosis. Elife 10 (2021).

34. A. Bond, S. Fiaz, K. Rollins, J. E. Q. Nario, E. T. Snyder, D. J. Atkins, S. J. Rosen, A. Granados, S. S. Dey, M. Z. Wilson, M. A. Morrissey, Prior Fc receptor activation primes macrophages for increased sensitivity to IgG via long-term and short-term mechanisms. Dev Cell 59, 2882–2896 e7 (2024).

35. M. R. Bowman, M. A. Crimmins, J. Yetz-Aldape, R. Kriz, K. Kelleher, S. Herrmann, The cloning of CD70 and its identification as the ligand for CD27. J Immunol 152, 1756–1761 (1994).

36. P. Bruhns, Properties of mouse and human IgG receptors and their contribution to disease models. [Preprint] (2012). 10.1182/blood-2012-01-380121.

37. G. Dekkers, A. E. H. Bentlage, T. C. Stegmann, H. L. Howie, S. Lissenberg-Thunnissen, J. Zimring, T. Rispens, G. Vidarsson, Affinity of human IgG subclasses to mouse Fc gamma receptors. MAbs 9, 767–773 (2017).

38. A. R. Temming, A. E. H. Bentlage, S. W. de Taeye, G. P. Bosman, S. N. Lissenberg-Thunnissen, N. I. L. Derksen, G. Brasser, J. Y. Mok, W. J. E. van Esch, H. L. Howie, J. C. Zimring, G. Vidarsson, Cross-reactivity of mouse IgG subclasses to human Fc gamma receptors: Antibody deglycosylation only eliminates IgG2b binding. Mol Immunol 127, 79–86 (2020).

39. S. Awasthi, L. M. Hook, N. Pardi, F. Wang, A. Myles, M. P. Cancro, G. H. Cohen, D. Weissman, H. M. Friedman, Nucleoside-modified mRNA encoding HSV-2 glycoproteins C, D, and E prevents clinical and subclinical genital herpes. Sci. Immunol. 4 (2019).

40. M. Boukhvalova, J. McKay, A. Mbaye, H. Sanford-Crane, C. G. Blanco Jorge, A. Huber, C. Herold Betsy, Efficacy of the Herpes Simplex Virus 2 (HSV-2) Glycoprotein D/AS04 Vaccine against Genital HSV-2 and HSV-1 Infection and Disease in the Cotton Rat Sigmodon hispidus Model. J Virol 89, 9825–9840 (2015).

41. N. Çuburu, K. Wang, K. N. Goodman, Y. Y. Pang, C. D. Thompson, D. R. Lowy, J. I. Cohen, J. T. Schiller, Topical Herpes Simplex Virus 2 (HSV-2) Vaccination with Human Papillomavirus Vectors Expressing gB/gD Ectodomains Induces Genital-Tissue-Resident Memory CD8 + T Cells and Reduces Genital Disease and Viral Shedding after HSV-2 Challenge. J. Virol. 89, 83–96 (2015).

42. M. Dupasquier, P. Stoitzner, A. Van Oudenaren, N. Romani, P. J. M. Leenen, Macrophages and dendritic cells constitute a major subpopulation of cells in the mouse dermis. Journal of Investigative Dermatology 123 (2004).

43. Y. H. Keith, E. Duchini, X. Lin, W. Kyaw, F. G. P. Weninger, R. Dhenni, A. J. Telfser, A. K. Grootveld, D. Barkauskas, A. Fontaine-Titley, S. Tikoo, R. Jain, W. Weninger, J. W. Frew, E. K. Deenick, R. Brink, L. K. Martin, T. Chtanova, L. D. Goldstein, R. A. Scolyer, G. V Long, U. Palendira, T. G. Phan, CSF1R-dependent CD169-positive macrophages locally constrain melanoma growth in the skin. Journal of Experimental Medicine 223, e20252239 (2026).

44. E. E. Walsh, G. Pérez Marc, A. M. Zareba, A. R. Falsey, Q. Jiang, M. Patton, F. P. Polack, C. Llapur, P. A. Doreski, K. Ilangovan, M. Rämet, Y. Fukushima, N. Hussen, L. J. Bont, J. Cardona, E. DeHaan, G. Castillo Villa, M. Ingilizova, D. Eiras, T. Mikati, R. N. Shah, K. Schneider, D. Cooper, K. Koury, M.-M. Lino, A. S. Anderson, K. U. Jansen, K. A. Swanson, A. Gurtman, W. C. Gruber, B. Schmoele-Thoma, Efficacy and Safety of a Bivalent RSV Prefusion F Vaccine in Older Adults. New England Journal of Medicine 388 (2023).

45. A. Papi, M. G. Ison, J. M. Langley, D.-G. Lee, I. Leroux-Roels, F. Martinon-Torres, T. F. Schwarz, R. N. van Zyl-Smit, L. Campora, N. Dezutter, N. de Schrevel, L. Fissette, M.-P. David, M. Van der Wielen, L. Kostanyan, V. Hulstrøm, Respiratory Syncytial Virus Prefusion F Protein Vaccine in Older Adults. New England Journal of Medicine 388 (2023).

46. B. M. Carreno, M. Collins, The B7 family of ligands and its receptors: New pathways for costimulation and inhibition of immune responses. [Preprint] (2002). 10.1146/annurev.immunol.20.091101.091806.

47. G. Vidarsson, G. Dekkers, T. Rispens, IgG subclasses and allotypes: From structure to effector functions. Front. Immunol. 5 (2014).

48. M. Guilliams, P. Bruhns, Y. Saeys, H. Hammad, B. N. Lambrecht, The function of Fcγ receptors in dendritic cells and macrophages. [Preprint] (2014). 10.1038/nri3582.

49. J. P. Coutelier, J. T. M. Van Der Logt, F. W. A. Heessen, G. Warnier, J. Van Snick, IgG2a restriction of murine antibodies elicited by viral infections. Journal of Experimental Medicine 165 (1987).

50. X. Chen, H. Gula, T. Pius, C. Ou, M. Gomozkova, L. X. Wang, O. Schneewind, D. Missiakas, Immunoglobulin G subclasses confer protection against Staphylococcus aureus bloodstream dissemination through distinct mechanisms in mouse models. Proc. Natl. Acad. Sci. U. S. A. 120 (2023).

51. S. Ribeiro, J. Mairhofer, C. Madeira, M. M. Diogo, C. Lobato Da Silva, G. Monteiro, R. Grabherr, J. M. Cabral, Plasmid DNA size does affect nonviral gene delivery efficiency in stem cells. Cell. Reprogram. 14 (2012).

52. P. Kreiss, B. Cameron, R. Rangara, P. Mailhe, O. Aguerre-Charriol, M. Airiau, D. Scherman, J. Crouzet, B. Pitard, Plasmid DNA size does not affect the physicochemical properties of lipoplexes but modulates gene transfer efficiency. Nucleic Acids Res. 27 (1999).

53. G. Nchinda, J. Kuroiwa, M. Oks, C. Trumpfheller, G. P. Chae, Y. Huang, D. Hannaman, S. J. Schlesinger, O. Mizenina, M. C. Nussenzweig, K. Überla, R. M. Steinman, The efficacy of DNA vaccination is enhanced in mice by targeting the encoded protein to dendritic cells. Journal of Clinical Investigation 118 (2008).

54. Y. J. Kwon, E. James, N. Shastri, J. M. J. Fréchet, In vivo targeting of dendritic cells for activation of cellular immunity using vaccine carriers based on pH-responsive microparticles. Proc. Natl. Acad. Sci. U. S. A. 102 (2005).

55. A. Bond, S. Fiaz, K. Rollins, J. E. Q. Nario, E. T. Snyder, D. J. Atkins, S. J. Rosen, A. Granados, S. S. Dey, M. Z. Wilson, M. A. Morrissey, Prior Fc receptor activation primes macrophages for increased sensitivity to IgG via long-term and short-term mechanisms. Dev. Cell 59 (2024).

56. G. Lemke, How macrophages deal with death. [Preprint] (2019). 10.1038/s41577-019-0167-y.

57. K. Weiskopf, N. S. Jahchan, P. J. Schnorr, S. Cristea, A. M. Ring, R. L. Maute, A. K. Volkmer, J. P. Volkmer, J. Liu, J. S. Lim, D. Yang, G. Seitz, T. Nguyen, D. Wu, K. Jude, H. Guerston, A. Barkal, F. Trapani, J. George, J. T. Poirier, E. E. Gardner, L. A. Miles, E. De Stanchina, S. M. Lofgren, H. Vogel, M. M. Winslow, C. Dive, R. K. Thomas, C. M. Rudin, M. Van De Rijn, R. Majeti, K. C. Garcia, I. L. Weissman, J. Sage, CD47-blocking immunotherapies stimulate macrophage-mediated destruction of small-cell lung cancer. Journal of Clinical Investigation 126 (2016).

58. R. Bouwstra, T. van Meerten, E. Bremer, CD47-SIRPα blocking-based immunotherapy: Current and prospective therapeutic strategies. Clin. Transl. Med. 12 (2022).

59. D. Huang, M. Xu, H. Wang, Y. Zhao, Z. Zhang, M. Yu, M. Zhou, J. Pan, H. Zeng, Z. Yu, Q. Yu, M. Wu, W. Xu, B. Zhou, B. Zhang, H. Li, L. Guo, P. Xie, SIRPα blockade therapy potentiates immunotherapy by inhibiting PD-L1+ myeloid cells in hepatocellular carcinoma. Cell Death Dis. 16 (2025).

60. P. Schriek, J. A. Villadangos, Trogocytosis and cross-dressing in antigen presentation. Curr Opin Immunol 83, 102331 (2023).

61. L. M. Wakim, M. J. Bevan, Cross-dressed dendritic cells drive memory CD8+ T-cell activation after viral infection. Nature 471, 629–632 (2011).

62. H. Harlin, Y. Meng, A. C. Peterson, Y. Zha, M. Tretiakova, C. Slingluff, M. McKee, T. F. Gajewski, Chemokine expression in melanoma metastases associated with CD8 + T-CeII recruitment. Cancer Res. 69 (2009).

63. M. E. Mikucki, D. T. Fisher, J. Matsuzaki, J. J. Skitzki, N. B. Gaulin, J. B. Muhitch, A. W. Ku, J. G. Frelinger, K. Odunsi, T. F. Gajewski, A. D. Luster, S. S. Evans, Non-redundant requirement for CXCR3 signalling during tumoricidal T-cell trafficking across tumour vascular checkpoints. Nat. Commun. 6 (2015).

64. M. Ruterbusch, K. B. Pruner, L. Shehata, M. Pepper, In Vivo CD4+ T Cell Differentiation and Function: Revisiting the Th1/Th2 Paradigm. [Preprint] (2020). 10.1146/annurev-immunol-103019-085803.

65. S. W. Kashem, M. Haniffa, D. H. Kaplan, Antigen-presenting cells in the skin. [Preprint] (2017). 10.1146/annurev-immunol-051116-052215.

66. B. Malissen, S. Tamoutounour, S. Henri, The origins and functions of dendritic cells and macrophages in the skin. [Preprint] (2014). 10.1038/nri3683.

67. D. Vanover, D. V Smith, E. L. Blanchard, E. Alonas, J. L. Kirschman, A. W. Lifland, C. Zurla, P. J. Santangelo, RSV glycoprotein and genomic RNA dynamics reveal filament assembly prior to the plasma membrane. Nat Commun 8, 667 (2017).

68. C. E. Jeffree, T. B. Lu, B. H. Tan, R. J. Sugrue, Analysis of the surface topology of respiratory syncytial virus particles that form on the surface of virus-infected cells. Virology 614, 110732 (2026).

69. A. G. Oomens, K. P. Bevis, G. W. Wertz, The cytoplasmic tail of the human respiratory syncytial virus F protein plays critical roles in cellular localization of the F protein and infectious progeny production. J Virol 80, 10465–10477 (2006).

70. S. P. Arachchige, W. Henke, M. Kalamvoki, E. B. Stephens, Structural Domains of the Herpes Simplex Type 1 gD Protein that Restrict HIV-1 Particle Infectivity. J Virol 95 (2021).

71. J. F. Brooks, J. Riggs, J. L. Mueller, R. Mathenge, W. Y. Wholey, A. R. Meyer, S. T. Yoda, V. S. Vykunta, H. V Nielsen, W. Cheng, J. Zikherman, Molecular basis for potent B cell responses to antigen displayed on particles of viral size. Nat Immunol 24, 1762–1777 (2023).

72. S. Shao, J. Geng, H. Ah Yi, S. Gogia, S. Neelamegham, A. Jacobs, J. F. Lovell, Functionalization of cobalt porphyrin–phospholipid bilayers with his-tagged ligands and antigens. Nat. Chem. 7, 438–446 (2015).

73. W.-C. Huang, S. Zhou, X. He, K. Chiem, M. T. Mabrouk, R. H. Nissly, I. M. Bird, M. Strauss, S. Sambhara, J. Ortega, E. A. Wohlfert, L. Martinez-Sobrido, S. V Kuchipudi, B. A. Davidson, J. F. Lovell, SARS-CoV-2 RBD Neutralizing Antibody Induction is Enhanced by Particulate Vaccination. Advanced Materials 32, 2005637 (2020).

74. R. Munoz-Moreno, V. Allaj, E. Gadee, J. M. Button, F. Diaz, M. S. Maddur, W. Chen, C. H. Hu, L. Martinez, A. Giannakou, A. L. Campbell, Y. Miteva, P. Guo, B. Huang, S. Shi, J. Lotvin, K. Tompkins, P. S. Allen, A. Solorzano, A highly stable lyophilized mRNA vaccine for Herpes Zoster provides potent cellular and humoral responses. NPJ Vaccines 10, 49 (2025).

75. J. Charan, N. Kantharia, How to calculate sample size in animal studies? [Preprint] (2013). 10.4103/0976-500X.119726.

76. B. S. Ou, J. Baillet, M. V. F. Interrante, J. Z. Adamska, X. Zhou, O. M. Saouaf, J. Yan, J. H. Klich, C. K. Jons, E. L. Meany, A. S. Valdez, L. Carter, B. Pulendran, N. P. King, E. A. Appel, Saponin nanoparticle adjuvants incorporating Toll-like receptor agonists drive distinct immune signatures and potent vaccine responses. Sci. Adv. 10 (2024).

