## Supplementary Materials for "An engineered IgG Fc-bearing protein activator of myeloid cells is a potent nucleic acid vaccine adjuvant"


Maria Salvador-Mira *et al.*

*Corresponding author. Email: pablo.garciav@umh.es


### This PDF file includes:

Supplementary Text

Figs. S1 to S3

Tables S1 to S2

### Supplementary Text:

Supplementary material provides additional figures, tables, and methodological information that support the results presented in the main text. Supplementary figures present additional experimental and analytical data, and supplementary tables provide detailed information on reagents and antibodies.

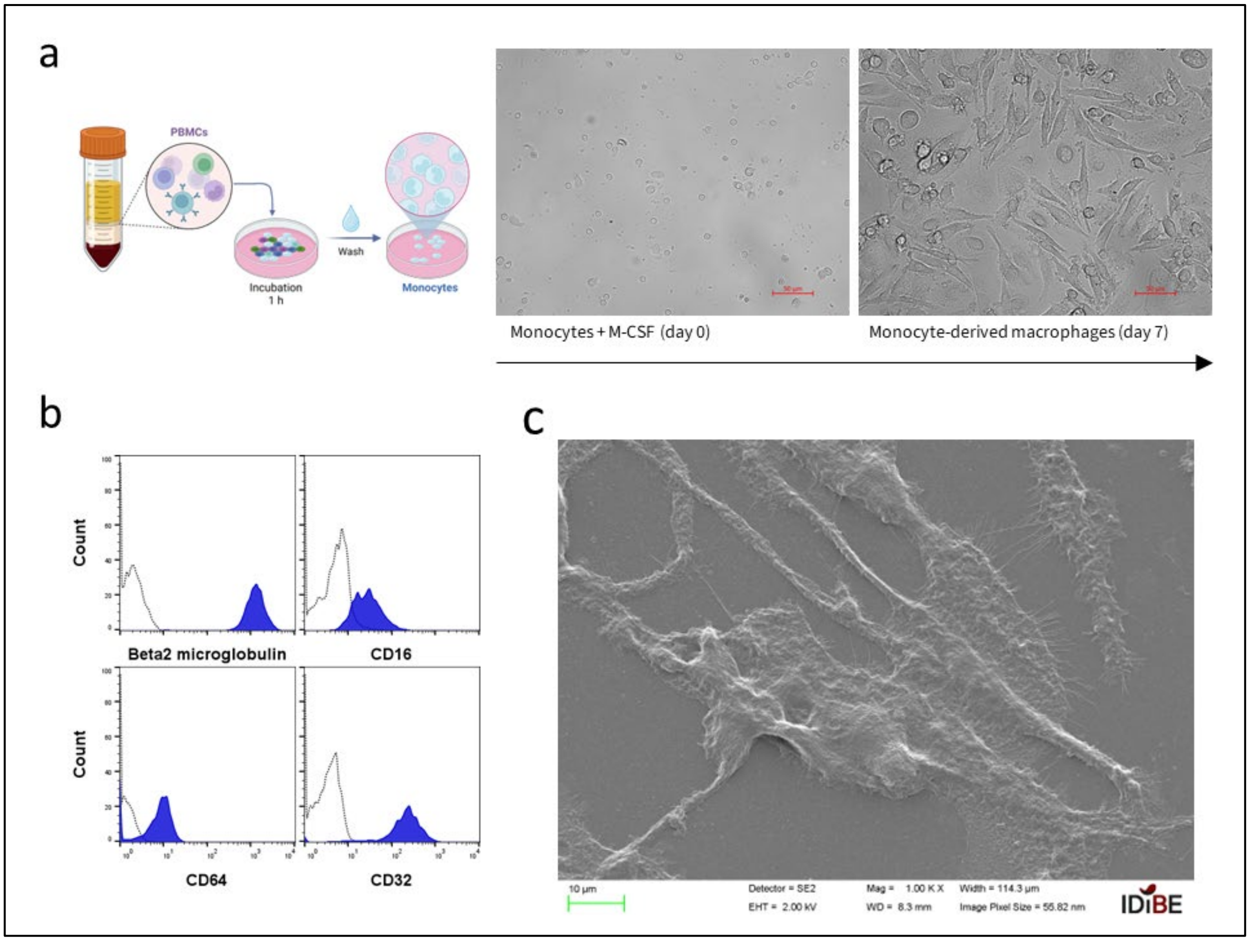


**Fig. S1.** (**a**) Blood monocyte isolation method diagram and representative images of monocyte cultures on day 0 and monocyte-derived macrophages on day 7 after addition of M-CSF. (**b**) Expression of commonly observed markers on the surface of MDMs, including three FcRs that potentially bind hNAVA. (**c**) Representative scanning electron microscopy image of MDM cultures obtained showing macrophage-like morphological features (e.g., filopodia). Figure S1a created with BioRender.com.

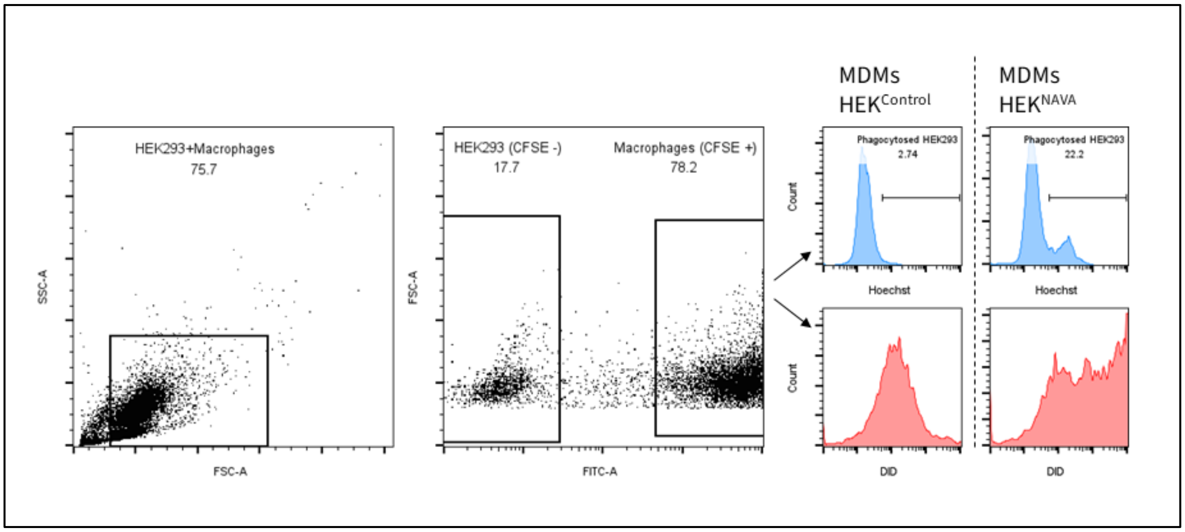


**Fig. S2.** Flow cytometry data analysis gating strategy to identify HEK 293 and MDMs and evaluate HEK 293 cell material (nuclei and membrane) by MDMs.

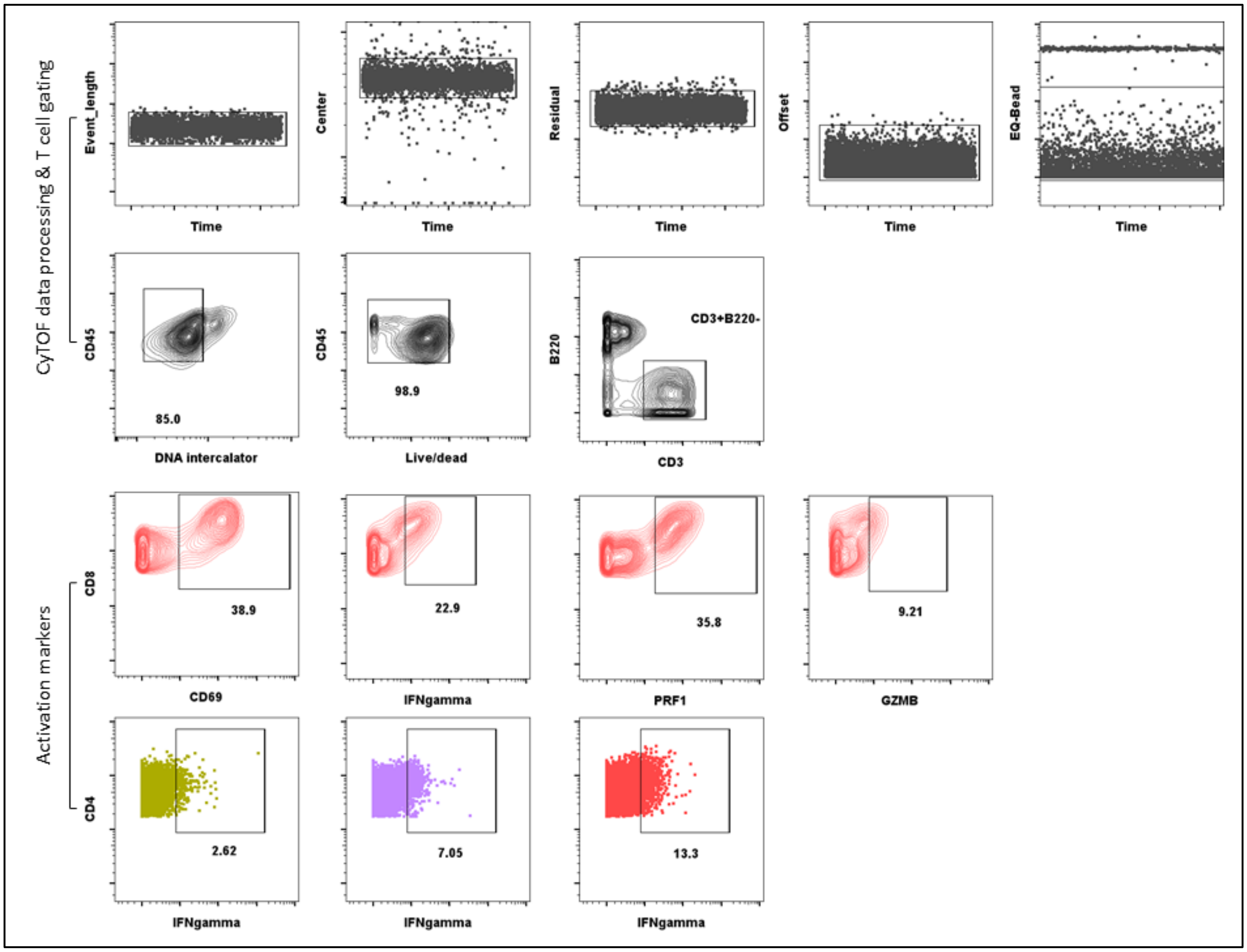



**Fig. S3.** Flow cytometry data analysis gating strategy for CyTOF data clean-up and immune phenotype and activation marker expression evaluation in AIM and ICS experiments in Fig 5.

| Target/ Reagent | Target species | Clone | Metal isotope | Isotype | Catalog no. | Manufacturer | Staining compartment |
|---|---|---|---|---|---|---|---|
| CD69 | antiMouse | H1-2F3 | 145Nd | Hamster IgG | 3145005B | Standard BioTools | Surface |
| CD4 | antiMouse | RM4-5 | 116Cd | Rat IgG2a, kappa | 92J004116 | Standard BioTools | Surface |
| CD25 | antiMouse | 3C7 | 151Eu | Rat IgG2b | 3151007B | Standard BioTools | Surface |
| CD3e | antiMouse | 145-2C11 | 152Sm | Armenian Hamster IgG | 3152004B | Standard BioTools | Surface |
| B220 (CD45R) | antiMouse | RA3-6B2 | 176Yb | Rat IgG2a, kappa | 91H036176 | Standard BioTools | Surface |
| CD8a | antiMouse | 53-6.7 | 168Er | Rat IgG2a, kappa | 3168003B | Standard BioTools | Surface |
| CD45 | antiMouse | 30-F11 | 89Y | Rat IgG2b, kappa | 3089005B | Standard BioTools | Surface |
| Granzyme B (GZMB) | antiMouse | GB11 | 198Pt | Mouse IgG1 | 3198002B | Standard BioTools | Intracellular |
| IFN-gamma | antiMouse | XMG1.2 | 165Ho | Rat IgG1 | 3165003B | Standard BioTools | Intracellular |
| Perforin-1 (PRF1) | antiMouse | OMAK-D | 172Yb | Rat IgG2a | 3172018B | Standard BioTools | Intracellular |
| Cell-ID Cisplatin | - | - | 195Pt | - | 201195 | Standard BioTools | Surface and intracelular (Viability) |
| Cell-ID Intercalator-Ir | - | - | 193Ir | - | 500093 | Standard BioTools | DNA |

**Table S1.** Antibody panel and additional reagents used for the HSV-2 AIM mass cytometry assay (related to Fig.5). Antibody characteristics and staining compartment are indicated, together with the reagents used for viability and DNA labeling.

| Target/ Reagent | Target species | Clone | Metal isotope | Isotype | Catalog no. | Manufacturer | Staining compartment |
|---|---|---|---|---|---|---|---|
| CD45 | antiMouse | 30-F11 | 89Y | Rat IgG2b kappa | 3089005B | Standard BioTools | Surface |
| MHC-II (I-A/I-E) | antiMouse | M5/114.15.2 | 106Cd | Rat IgG2b kappa | 92J012106 | Standard BioTools | Surface |
| CD3e | antiMouse | 145-2C11 | 152Sm | Armenian hamster IgG | 3152004B | Standard BioTools | Surface |
| CD11b | antiMouse | M1/70 | 154Sm | Rat IgG2b kappa | 3154006B | Standard BioTools | Surface |
| CD14 | antiMouse | Sa14-2 | 156Gd | Rat IgG2a kappa | 3156009B | Standard BioTools | Surface |
| F4/80 | antiMouse | BM8 | 159Tb | Rat IgG2a kappa | 3159009B | Standard BioTools | Surface |
| CD11c | antiMouse | N418 | 161Dy | Armenian hamster IgG | 92J002161 | Standard BioTools | Surface |
| CD86 | antiMouse | A17199A | 163Dy | Rat IgG2a kappa | 92J022163 | Standard BioTools | Surface |
| B220 (CD45R) | antiMouse | RA3-6B2 | 176Yb | Rat IgG2a kappa | 91H036176 | Standard BioTools | Surface |
| Cell-ID Cisplatin | - | - | 195Pt | - | 201195 | Standard BioTools | Surface and intracelular (Viability) |
| Cell-ID Intercalator-Ir | - | - | 193Ir | - | 500093 | Standard BioTools | DNA |

**Table S2.** Antibody panel and additional reagents used for mass cytometry analysis of dissociated mouse skin (related to Fig.7). Antibody characteristics and staining compartment are indicated, together with the reagents used for viability and DNA labeling.
